# Glucose flux through hexokinase 2 licenses HIF1α-induced BNIP3/NIX mitophagy

**DOI:** 10.64898/2026.12.17.774813

**Authors:** Catharina J. Küng, Grace Khuu, Susanne I. Wudy, Jumana Yousef, Laura F. Gianni, Thanh Ngoc Nguyen, David Komander

## Abstract

The mitophagy receptors BNIP3 and NIX are induced by hypoxia-inducible factor 1α (HIF1α) and drive clearance of mitochondria in a variety of programmed and developmental settings. Deregulated or untimely mitochondrial depletion poses the inherent risk that cells experience an energy crisis, and recent work has shown how BNIP3 and NIX protein levels are tightly controlled.

We hypothesised that cells may assess their metabolic state prior to initiating mitophagy. Using quantifiable mitophagy assays in continuous- and primary cell lines, we find that pharmacological stabilisation of HIF1α induces mitophagy in full-glucose medium. However, mitophagy is abrogated when glucose is replaced with D-galactose or pyruvate, regardless of BNIP3/NIX receptor abundance. Proteomic profiling of the mitochondrial outer membrane identified hexokinase 2 (HK2) amongst the proteins enriched on mitochondria after HIF1α stabilisation, alongside BNIP3 and NIX. HK2 knockout abolishes HIF1α-induced mitophagy and reduces BNIP3/NIX accumulation. Rescue experiments with HK2 mutants reveal that HK2 catalytic activity and glucose binding are crucial to enable mitophagy, which is further corroborated by HK2 inhibition, which blocks HIF1α-mediated mitophagy, even in conditions where receptors are abundant. Physiologically, HK2 deletion or lack of glucose prevents a metabolic shift from oxidative phosphorylation to glycolysis, sustaining mitochondria even when HIF1α is stabilised.

Our work uncovers a previously unappreciated metabolic licensing step, in which cells require glucose and HK2 activity, and switch to glycolysis, prior to mitochondrial degradation.

## Introduction

Mitophagy, the selective autophagic removal of mitochondria, is the cell’s predominant mechanism for clearing mitochondria, and is physiologically important as defects in mitophagy pathways can cause human diseases such as Parkinson’s disease ^1–3^. However, an overactivation of mitophagy is similarly dangerous for cells, as an overt removal of mitochondria depletes mitochondrial content and oxidative capacity, leaving cells vulnerable to energetic failure and cell death ^4^. Strikingly, while it is possible to remove all mitochondria from cells in tissue culture settings ^5,6^, an overactivation of mitophagy and loss of healthy mitochondria, likewise results in human disease ^7^. It is unclear how cells sense whether it is safe to remove their mitochondria.

Multiple mitophagy pathways co-exist in cells ^8,9^. The ubiquitin-driven PINK1/Parkin pathway clears damaged mitochondria marked by loss of mitochondrial membrane potential. In a sophisticated and by-now well understood cascade of PINK1 and Parkin activation steps, Parkin E3 ligase activity deposits ubiquitin signals on damaged mitochondria, which recruits autophagy machineries for encapsulation and subsequent lysosomal degradation ^10–16^. A second mitophagy pathway, termed receptor-mediated mitophagy, is thought to not depend on mitochondrial damage, but requires the presence of mitochondrial outer membrane proteins including BNIP3 and NIX (also known as BNIP3L), which directly tether mitochondria to the autophagic machinery. Intrinsic LC3 interacting regions (LIRs), and minimal essential regions (MER) ^17–20^ in BNIP3 and NIX, bind to WIPI2 and WIPI3, respectively, and WIPI proteins in turn recruit the ULK1 complex ^21,22^. Tethering WIPI2 to the mitochondrial surface is sufficient to initiate mitophagy ^23^.

Receptor-mediated mitophagy is activated when mitochondria are removed as a programmed or adaptive response rather than as damage control. For example, reticulocyte maturation depends on NIX-mediated mitophagy ^24,25^, which depletes mitochondria and switches cellular energy production from oxidative phosphorylation (OXPHOS) in mitochondria to cytosolic glycolysis. Metabolic reprogramming also occurs in other BNIP3/NIX-dependent processes such as neurogenesis, cardiomyocyte differentiation and in low oxygen / hypoxia conditions ^24–27^, but can be more complex in sequence, and has also been linked to additional metabolic pathways ^28,29^.

It is thought that the protein levels of BNIP3 and NIX regulate the rate of receptor-induced mitophagy ^30–32^. In basal conditions, BNIP3 and NIX are expressed but protein levels are kept low due to continuous degradation via SKP1/Cullin 1/F-box protein (SCF)-mediated ubiquitination. An SCF adaptor complex comprising F-box and leucin-rich repeat protein 4 (FBXL4) and the protein phosphatase targeting COQ7 (PPTC7) mediates constitutive NIX and BNIP3 degradation on mitochondria ^30,33–36^. FBLX4 is anchored in the mitochondrial outer membrane (MOM) via a transmembrane segment and recruits the SKP1 and Cullin machinery. PPTC7 is a mitochondrial phosphatase with roles inside and outside of mitochondria. When stabilised on the cytosolic side of the MOM, it forms a co-adaptor complex with FBXL4, and directly binds NIX or BNIP3, positioning the receptors for SCF-mediated ubiquitination and subsequent proteasomal degradation ^7,30–33,35–38^. Loss of either FBXL4 or PPTC7 cause BNIP3 and NIX to hyperaccumulate, which drives constitutive mitophagy. Biallelic loss-of-function variants in *FBXL4* cause encephalomyopathic mitochondrial DNA depletion syndrome 13 (MTSSD13), which is pathologically defined by BNIP3/NIX hyperaccumulation, excessive mitophagy and loss of mitochondria ^39^. Recessive *PPTC7* variants have more recently been described in patients with hypomyelinating leukodystrophy, recurrent lactic acidosis and anaemia ^40^. While other non-mitophagic roles of PPTC7 may contribute, the patient fibroblasts also show a signature of unrestrained BNIP3/NIX-mediated mitophagy ^40^. Another regulator of BNIP3/NIX mitophagy is the outer mitochondrial transmembrane protein 11 (TMEM11), which binds BNIP3 and NIX through their transmembrane regions and co-enriches with them at sites of mitophagosome formation ^41^. TMEM11 is thought to decrease basal mitophagy flux by recruiting the mitophagy repressor armadillo-repeat protein ARMC1 ^42^. Mitophagy induction dislodges ARMC1 from TMEM11, which in turn enables interaction of TMEM11 with NIX/BNIP3 which shields the receptors from PPTC7/FBXL4-mediated turnover^42^. Together, these mechanisms provide a tight control of BNIP3 and NIX protein levels in cells.

BNIP3 and NIX are induced in low oxygen/hypoxia settings, as transcriptional targets of hypoxia-inducible factor (HIF) 1α, and accumulate in response to HIF1α stabilisation ^30,43–46^. In normoxic conditions, prolyl hydroxylases (PHDs) trigger HIF1α degradation; hypoxia inhibits PHDs and stabilises HIF1α^47,48^. Pharmacological tools that achieve similar effects include Deferiprone (DFP), a pleiotropic iron chelator that inactivates enzymes including PHDs, and Roxadustat, a clinically approved small molecule PHD enzyme inhibitor without iron chelating activity ^49–52^. Both compounds trigger mitophagy by inducing NIX/BNIP3 ^46,53^, yet both activate the entire HIF1α transcriptional programme, which also includes e.g. metabolic proteins (GLUT1, HK2, LDHA and PDK1) ^54–56^.

HIF1α thus simultaneously induces the machinery to degrade mitochondria and the machinery to sustain energy levels to become independent of mitochondrial respiration. We wondered whether glycolysis is linked to HIF1α-induced mitophagy, and whether it is a consequence of mitochondrial depletion, or a prerequisite for mitochondrial clearance. In the first scenario, glycolysis would be an ad-hoc, downstream compensation mechanism, which has been suggested ^27,57^. In the second scenario, glycolysis activation could act as an upstream licensing step, an unrecognised checkpoint of mitophagy, to ensure that cell energy levels are protected before committing to mitophagy. A glucose-dependence of DFP-induced mitophagy has been suggested, though mechanisms remained unclear ^46^.

Here we show that HIF1α-induced mitophagy has a strict, graded requirement for glucose, and cannot proceed in presence of an alternative carbon source. Glucose is not required for HIF1α stabilisation but is essential for BNIP3/NIX-mitophagy. Proteomics of the mitochondrial outer membrane and targeted knockouts identify hexokinase 2 (HK2) as a novel regulatory node of mitophagy. We show that the catalytic activity of HK2, rather than its residence on mitochondria, is important for establishing HIF1α-mitophagy. Our data reveal HK2 as a key upstream mediator of metabolic reprogramming, to initiate glycolysis and license mitophagy prior to mitochondrial clearance.

## Results

### Investigating HIF1α-mediated mitophagy

Several reports show that NIX/BNIP3-dependent mitophagy proceeds after DFP-induced iron depletion, and subsequent HIF1α stabilisation upregulates BNIP3 and NIX protein ^28,46,58^. However, iron depletion is pleiotropic, affecting the entire family of Fe(II)-dependent dioxygenases as well as Fe-S cluster assembly, and can trigger mitophagy through HIF1α-independent routes such as mitochondrial ferritin induction ^59–61^. Treatment of cells with the PHD inhibitor Roxadustat, constitutes an alternative, more selective pharmacological pathway to HIF1α-induced BNIP3/NIX mitophagy activation, and has been established *in vivo* ^62^ and iNeurons ^63^. We extended these findings to HeLa cells expressing mt-Keima, a mitochondria-targeted pH-sensitive fluorescent protein that shifts in excitation wavelength upon delivery of mitochondria to the lysosome ^64^. Cells treated with Roxadustat for 48 h produced a large increase in acidic mitochondrially targeted Keima (mt-Keima) volume per cell in wild-type (WT) cells (**Fig 1A, Fig EV 1A**). The response was abolished in BNIP3/NIX double-knockout (DKO) cells and in HIF1α KO cells. Untreated cells did not show substantial basal mitophagy in either cell line **(Fig 1A, Fig EV 1A**). We also used an alternative, pulse-chase mitophagy reporter based on the Halo-tagged mitochondrial target sequence (MTS) of the mitochondrial protein F_0_-ATPase subunit Su9 ^65^.^65^ The Halo tag is normally degraded in the lysosome, but is stabilised in presence of Halo-ligand. The amount of degradation-resistant, liganded Halo can be quantified by immunoblotting and is reflective of mitophagy flux. In HeLa cells stably expressing pMRX-IB-pSu9-HaloTag7-mGFP (labelled as pSu9-Halo-GFP), Roxadustat treatment induces mitophagy, which is abolished upon HIF1α KO or BNIP3/NIX DKO (**Fig 1B, Fig EV 1B**). Individual KO of NIX or BNIP3 show a reduction in mitophagy, which is more prominent in BNIP3 KO (**Fig 1B, Fig EV 1B**). Roxadustat treatment of HeLa cells hence induces mitophagy, in a HIF1α and BNIP3/NIX-dependent manner and was used alongside DFP in the remainder of this study.

**Figure 1.**
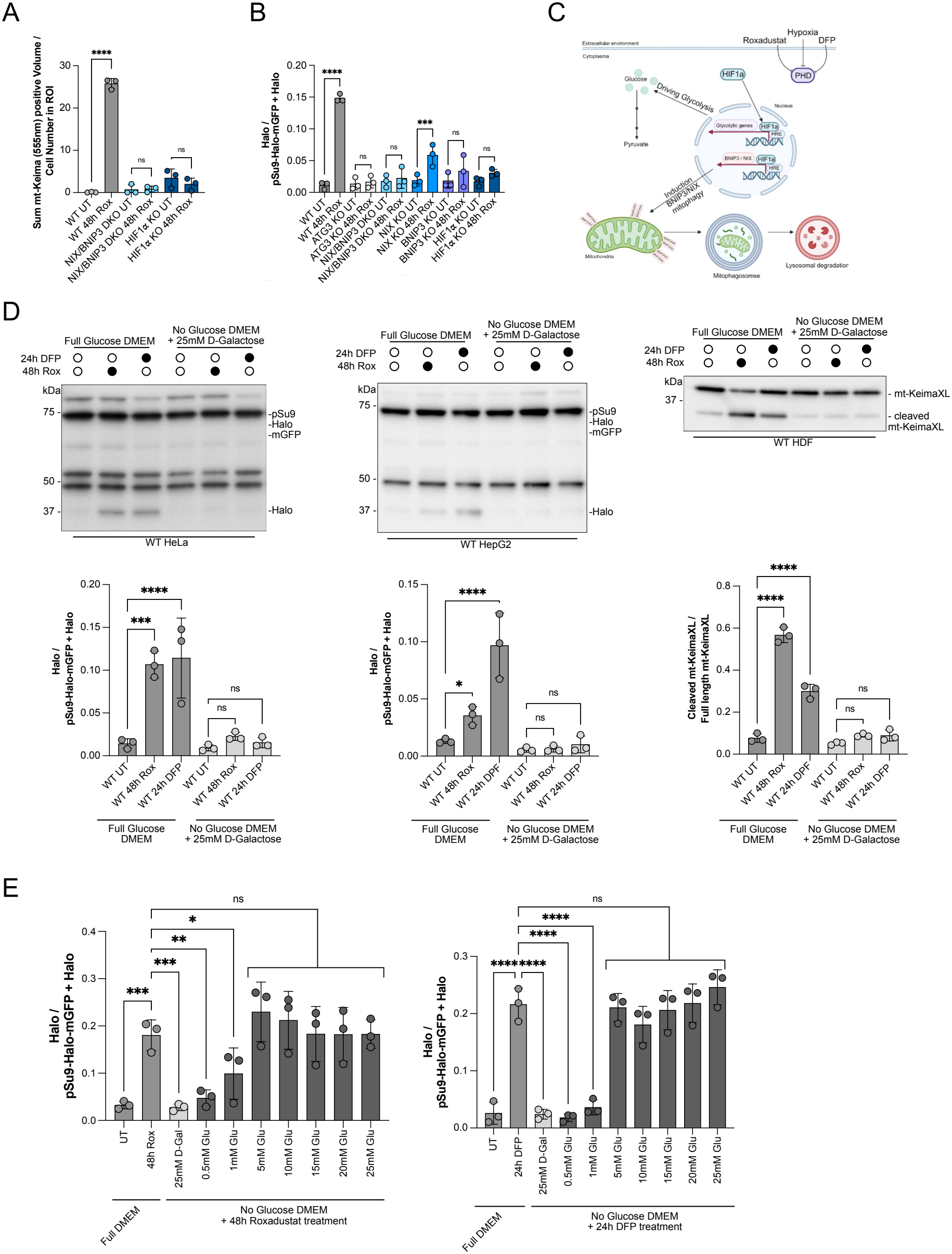
Glucose availability gates HIF1α-induced mitophagy. **A** Quantification of mitophagy in mt-Keima expressing HeLa as the summed volume of acidic (555 nm-excited) mt-Keima signal normalised to cell number in region of interest (ROI). Wild-type (WT), BNIP3/NIX double knock-out (DKO) or HIF1α KO cells were untreated (UT) or treated with Roxadustat (80 µM, 48 h). Representative confocal life cell images are shown in **Fig EV1A**. **B** Quantification of mitophagy by HaloTag processing in HeLa cells expressing the mitochondrial matrix reporter pSu9-Halo-mGFP, calculated as Halo / (pSu9-Halo-mGFP + Halo). WT, ATG3 KO, NIX KO, BNIP3 KO, BNIP3/NIX DKO and HIF1α KO cells were left untreated (UT) or treated with Roxadustat (80 µM, 48 h). Representative immunoblots are shown in **Fig EV1B**. **C** Schematic of HIF1α signalling in mitophagy. HIF1α is stabilised by inhibition of by prolyl hydroxylase (PHD), via hypoxia, or via pharmacological inhibitors such as Roxadustat or the iron chelator deferiprone (DFP). HIF1α-dependent gene transcription induces genes encoding for glycolytic enzymes, as well as the mitophagy receptors BNIP3 and NIX, leading to subsequent increase in glycolysis and BNIP3/NIX mediated mitophagy, and lysosomal degradation of mitochondria. **D** Representative immunoblots (upper) with quantification (lower) of mitophagy in WT HeLa (left), hepatocellular carcinoma G2 cells (HepG2, centre) and primary human dermal fibroblasts (HDF, right) maintained in full-glucose DMEM (25 mM) or in glucose-free DMEM supplemented with 25 mM D-galactose, untreated (UT) or treated with Roxadustat (80 µM, 48 h) or DFP (1 mM, 24 h). Mitophagy in HeLa and HepG2 cells was measured by HaloTag processing; mitophagy in HDF cells was measured by cleavage of mt-KeimaXL. **E** Quantification of pSu9-Halo-mGFP processing in WT HeLa cells treated with Roxadustat (80 µM, 48 h) or DFP (1 mM, 24 h) in full DMEM, glucose-free DMEM plus 25 mM D-galactose, or glucose-free DMEM supplemented with 0.5 to 25 mM glucose as indicated. For representative immunoblots, see **Fig EV1D**. For immunoblots assessing NIX and BNIP3 levels, see **Fig EV1E**. *Data information:* Data are mean ± SD of n = 3 independent biological replicates per condition. Significance was assessed by One-Way ANOVA with Fisher’s LSD test, ns = not significant; *P < 0.05; **P < 0.01; ***P < 0.001; ****P < 0.0001.

Stabilised HIF1α induces transcription via hypoxia response elements (HREs) in the promotor regions of >100 target genes, and its glycolytic arm is among the most prominent transcriptional subprogrammes ^66,67^. HIF1α-stabilisation induces mitophagy, but also enhances glucose uptake, and glucose metabolism. These outputs are typically treated as parallel consequences of the same stimulus, but we sought to test if and how glucose and active glycolysis, is linked to HIF1α mediated mitophagy (**Fig 1C**).

### Glucose availability licenses HIF1α-mediated mitophagy

We switched cells from full-glucose DMEM into glucose-free medium supplemented with 25 mM D-galactose. Galactose enters glycolysis through the Leloir pathway slowly enough to yield no net glycolytic ATP, which requires cells to meet their energy demand through mitochondrial OXPHOS, unmasking mitochondrial dependence in cell culture ^68^. D-galactose does not interfere with HIF1α stabilisation (**Fig EV 1C**).

Strikingly, HIF1α-induced mitophagy depended on glucose availability, in three cell lines tested. In HeLa and HepG2 cancer cell lines stably expressing pSu9-Halo-GFP, the Halo cleavage band was induced similarly prominently by both DFP and Roxadustat in presence of glucose, but was absent in glucose-free media (**Fig 1D**). In primary human dermal fibroblasts (HDFs) expressing mt-KeimaXL (enabling a similar mitophagy flux readout by Western-blotting ^26^), a stabilised cleaved mt-Keima band was present with, but not without glucose after DFP or Roxadustat treatment (**Fig 1D**). These results align with previous findings using DFP in SH-SY5Y cells ^46^, and collectively suggest a surprising, unappreciated requirement of glucose prior to mitophagy initiation.

Titrating glucose back into galactose-based medium in HeLa cells quantitatively re-established HIFα-induced mitophagy. Roxadustat-induced mitophagy was absent at 0.5 mM glucose, partially restored at 1 mM, and fully restored from 5 mM upward, with no further gain between 5 and 25 mM (**Fig 1E, Fig EV 1D**). DFP gave a similar profile (**Fig 1E, Fig EV 1E**). Glucose titration did not induce BNIP3/NIX levels under normoxic conditions (**Fig EV 1D-E**). Strikingly, Roxadustat or DFP failed to fully induce BNIP3 (and partly NIX protein levels), without, or with low amounts of glucose (0.5-1 mM), and required 5 mM glucose for full induction (**Fig EV 1D-E**). Such switch-like dose-response saturating around physiological glucose levels, rather than a proportional response to glycolytic capacity, has not been reported, and points towards a metabolic threshold or metabolic licensing of mitophagy.

Closer inspection of the biochemical data in HeLa cells but also other cell lines, unveils further fascinating insights and differences. DFP and Roxadustat induce BNIP3 and NIX in each experiment, but while NIX induction appears to be unresponsive to glucose concentration, we observed a marked upregulation of BNIP3 in presence of 5 mM glucose, coinciding with complete rescue of mitophagy levels (**Fig EV 1D-E**). With DFP treatment, both NIX and BNIP3 show marked upregulation between 1 and 5 mM glucose (**Fig EV 1E**). HDF cells behave similar to HeLa cells, and induce NIX and BNIP3 levels upon DFP or Roxadustat much less without glucose, HepG2 cells fully induce both proteins upon DFP or Roxadustat also in absence of glucose (**Fig EV 1F**), however this does not trigger mitophagy (**Fig 1D**). This cell- and/or tissue-specificity is striking and suggests that the metabolic dependence on glucose is upstream of other effects of HIF1α induction, including the availability of BNIP3 and NIX proteins.

### Glucose availability enables mitophagy upstream of mitochondrial metabolism

Under normal metabolic conditions, induction of glycolysis *per se* supports highest net-ATP production, by breaking down glucose to pyruvate, and feeding pyruvate as a carbon-source into the mitochondrial citric acid/Krebs cycle (**Fig EV 1G**). We tested whether defective HIF1α-mediated mitophagy in the absence of glucose, could be re-established by pyruvate. However, substituting glucose with 1 mM pyruvate did not restore DFP-induced, and only restored a small fraction of Roxadustat-induced mitophagy (**Fig EV 1H**) in HeLa cells. BNIP3 and NIX levels remained similarly reduced in the absence of glucose with supplementation of either pyruvate or D-galactose, upon Roxadustat or DFP treatment (**Fig EV 1I**), again with NIX being less responsive to glucose depletion than BNIP3.

Hence, HIF1α-induced mitophagy did not require presence of a carbon source as such, or responded to a possible increase in OXPHOS facilitated by pyruvate substitution, but somehow responded specifically to glucose levels upstream of pyruvate production, and required HIF1α pathway activation, beyond BNIP3/NIX induction.

### Mitochondrial responses to HIF1α induction

We were missing a regulatory node that connected glucose metabolism with mitochondrial degradation. We hypothesised that such node may be directly associated with mitochondria, and perhaps even interacted with stabilised mitophagy receptors and/or their associated mitophagy machinery. To identify proteins that specifically associated with mitochondria upon HIF1α induction, we utilised isolated mitochondria from HeLa cells. We needed a window in which HIF1α mediated BNIP3/NIX mitophagy is activated, but mitochondria were not yet engulfed by the autophagosome. A time course of DFP-treatment from 0 to 16 h in WT HeLa cells expressing the mt-Keima mitophagy reporter showed mitophagy flux significantly establishing after 10 h of induction (**Fig EV 2A**). Importantly, BNIP3 and NIX protein levels accumulate on mitochondria progressively between 6 h and 12 h of DFP treatment in WT HeLa cells (**Fig 2A**). In PPTC7 KO and FBXL4 KO HeLa cells, where constitutive receptor turnover is lost, BNIP3 and NIX were already elevated before treatment and accumulated further and earlier upon DFP addition (**Fig 2A**). We wondered whether mitophagy still increases when receptors are already abundant; a factor required specifically for the HIF1α-induced component might remain identifiable against a high receptor background. Six hours of DFP treatment was selected as a sensible timepoint when receptors were fully present and mitochondrial clearance had not yet been completed in WT HeLa cells.

**Figure 2.**
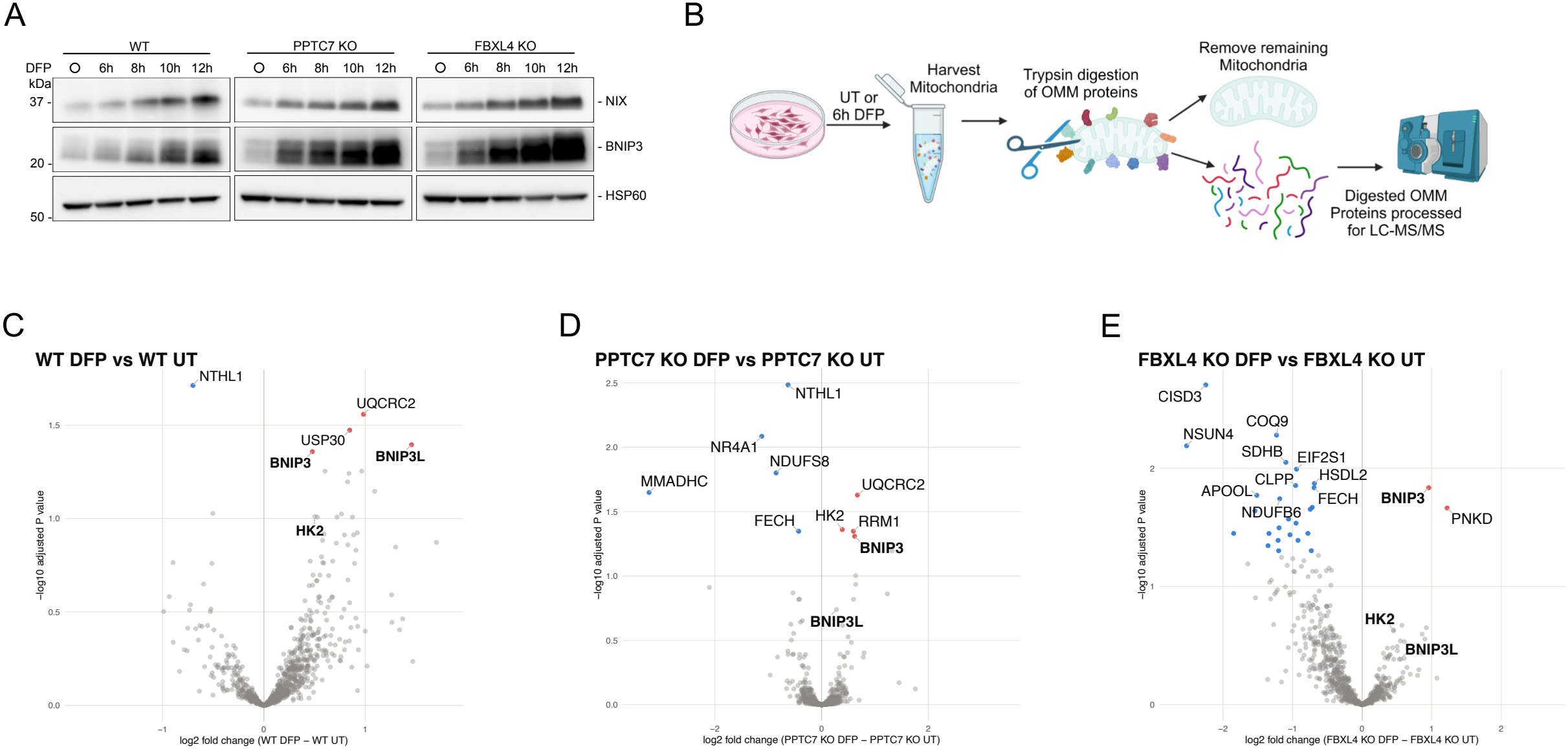
MOM proteomic profiling during HIF1α-induced mitophagy. **A** Representative immunoblots of mitochondria isolated from WT, PPTC7 KO and FBXL4 KO HeLa cells treated with DFP (1 mM, 24 h) for the indicated times, and probed for NIX, BNIP3 and mitochondrial HSP60. N = 3 independent biological replicates per condition. **B** Workflow for MOM proteomics: mitochondria isolated from indicated HeLa cell lines left untreated (UT) or treated with DFP (6 h, 1 mM) were digested with trypsin for 2 h at 24 °C. Residual organelle debris was removed by centrifugation, and the remaining supernatant containing proteins and peptides were processed and digested to peptide fragments for subsequent analysis by LC-MS/MS. **C-E** Volcano plots of MOM surface proteomes comparing DFP (1 mM, 6 h) treated with untreated (UT) samples, in WT (**C**), PPTC7 KO (**D**) and FBXL4 KO (**E**) backgrounds. Significantly enriched proteins are shown in red and significantly depleted proteins in blue. Grey dots indicate proteins that are not significantly enriched or depleted. Axes show log₂ fold change against −log₁₀ adjusted *P* value.

### Mitochondrial surface proteomics after HIF1α-mitophagy induction

Isolated mitochondria from WT, PPTC7 KO and FBXL4 KO HeLa cells were digested with trypsin to release cytosolic domains of mitochondrial outer membrane proteins, and proteins associated with the mitochondrial surface. The remaining mitochondrial fraction consisting of matrix and inner membrane proteins was removed by centrifugation. Mitochondrial surface fractions were analysed by LC-MS/MS as previously described ^13^ (**Fig 2B**). Identified proteins were filtered against the MitoCarta 3.0 inventory and assigned sub-mitochondrial localisation from its annotations ^69^. Data were analysed in Volcano plots for matching treatment conditions, revealing enrichment or depletion of mitochondrial outer membrane and associated proteins.

We first compared genotypes at baseline, where the two knockouts produced a shared signature. Relative to wild-type untreated (WT UT), both PPTC7 KO and FBXL4 KO mitochondrial surface proteome were enriched for BNIP3L, RAF1, CLIC4, TYMS and ATG9A, and depleted of MRPS12, MTFR1 and MMAB (**Fig EV 2B-C**). BNIP3 was elevated on FBXL4 KO mitochondria but did not reach significance compared to WT UT. Reciprocal enrichment of PPTC7 on FBXL4 KO mitochondria indicates that the phosphatase accumulates on the outer membrane when its partner ligase is absent (**Fig EV 2C**).

More important for our purpose were comparisons after DFP-mediated HIF1α-induction (**Fig 2C-E**). DFP treatment did not strongly perturb mitochondrial surface proteomes in either WT or PPTC7 KO cells. De-enriched proteins reflect mitochondrial responses to iron depletion; all proteins utilise iron or are involved in iron dependent processes. We focused on significantly enriched proteins, which in WT cells included BNIP3 and NIX, as well as USP30, the sole mitochondrial deubiquitinase, and UQCRC2 (Ubiquinol-Cytochrome C Reductase Core Protein 2). Neither was previously associated with DFP treatment or HIF1α signalling. In FBXL4 KO cells, DFP significantly enriched only BNIP3 and PNKD against widespread depletion of inner-membrane and matrix facing proteins. The scale of this depletion indicates that FBXL4 loss drives mitochondrial remodelling, to an extend that it confounded the comparison, and we therefore focused on the PPTC7 KO dataset. In PPTC7 KO cells treated with DFP, UQCRC2 and RRM1 (ribonucleotide reductase catalytic subunit M1, an RNA modifying enzyme) are significantly enriched. The third, and most interesting protein enriched in PPTC7 KO cells upon DFP treatment, was hexokinase 2 (HK2) (**Fig 2B**), a rate-limiting enzyme in glycolysis which is induced by HIF1α signalling ^70^. Indeed, HK2 was found enriched in both other datasets, though did not reach a threshold of significance (**Fig 2A,C**).

### HK2 is required for HIF1α−mediated mitophagy

In mitochondrial fractions isolated from our isogenic set of HeLa cell lines, treated for 6 h with DFP, HK2 protein levels were indeed elevated, with further relative increase in BNIP3/NIX DKO, PPTC7 KO and FBXL4 KO compared to WT cells (**Fig 3A**). Under basal conditions, BNIP3 and NIX are low on WT mitochondria, and increased upon DFP treatment. Loss of regulatory BNIP3/NIX-turnover in PPTC7 KO or FBXL4 KO cells, similarly increased levels of basal NIX and BNIP3, and DFP further enriches the receptors on mitochondria (**Fig 3A**). DFP or Roxadustat treatment also induce mitophagy, and the increase in BNIP3 and NIX levels mirrored the extent to which mitophagy was induced (**Fig EV 3A**).

**Figure 3.**
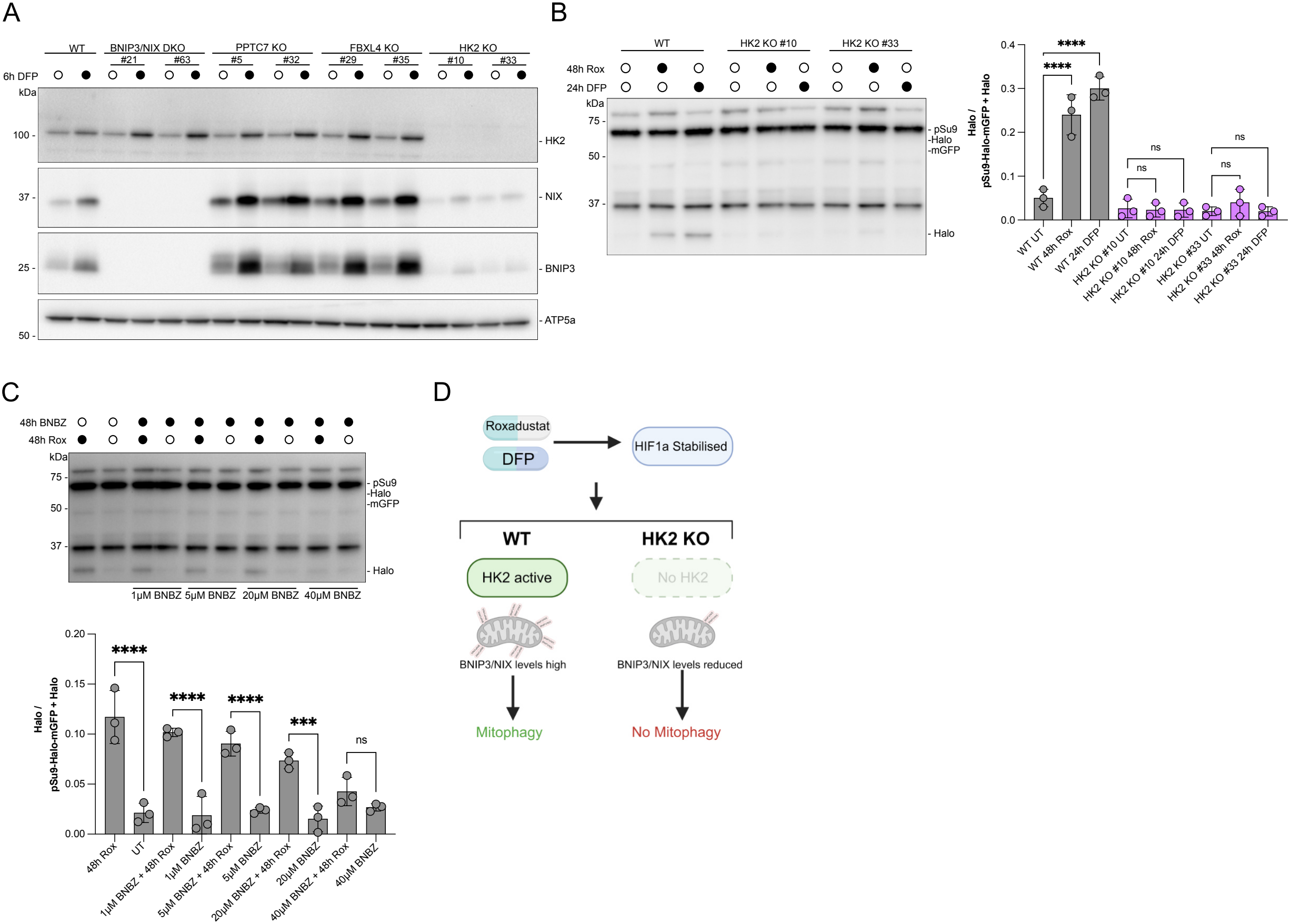
Hexokinase 2 is required for HIF1α-induced mitophagy. **A** Representative immunoblots of WT, BNIP3/NIX DKO (clones #21 and #63), PPTC7 KO (clones #5 and #32), FBXL4 KO (clones #29 and #35) and HK2 KO (clones #10 and #33) HeLa cells, untreated (UT) or treated with DFP (1 mM, 6 h), probed for HK2, NIX, BNIP3 and ATP5A (a mitochondrial inner membrane protein). **B** Mitophagy shown as pSu9-Halo-mGFP processing in WT HeLa and two independent HK2 KO clones (#10 and #33), UT or treated with Roxadustat (80 µM, 48 h) or DFP (1 mM, 24 h). Representative immunoblot (left) with quantification (right). **C** Mitophagy shown as pSu9-Halo-mGFP processing in WT HeLa treated with Roxadustat (80 µM, 48 h) in the presence of benitrobenrazide (BNBZ) at the indicated concentrations (1 µM, 5 µM, 20 µM or 40 µM) or with BNBZ alone. Cells receiving the BNBZ treatment were pre-treated at indicated concentrations for 30 min, and were also treated with Quinoline-Val-Asp-Difluorophenoxymethylketone (Q-VD-OPH, a pan-caspase inhibitor to block apoptosis, 1 µM). Representative immunoblot (upper) with quantification (lower). **D** Schematic of HIF1α stabilisation by Roxadustat or DFP induces BNIP3 and NIX, and drives mitophagy in WT cells. In the absence of HK2, receptor levels remain low and no mitophagy occurs. *Data information:* Data are mean ± SD of n = 3 independent biological replicates per. Significance was assessed by One-Way ANOVA with Fisher’s LSD test, ns = not significant; *P < 0.05; **P < 0.01; ***P < 0.001; ****P < 0.0001.

Strikingly, in HK2 KO cells, BNIP3 and NIX protein levels are depleted compared to WT cells and failed to increase to the same extend with DFP treatment (**Fig 3A**). Similar results were obtained in whole-cell lysates, where HK2 KO cells showed markedly reduced BNIP3 and NIX protein levels at steady state. Importantly, HK2 KO did not change HIF1α protein levels (**Fig EV 2D**).

Moreover, HK2 KO abolishes mitophagy induction upon Roxadustat or DFP treatment (**Fig 3B**). HK2 activity can be pharmacologically inhibited by benitrobenrazide (BNBZ), a glucose-competitive trihydroxybenzylidene arylhydrazide with selectivity for HK2 over HK1 and glucokinase ^71^. Pretreatment of WT HeLa with BNBZ for 30 min, prior to Roxadustat addition for a further 48 h, reduced mitophagy in a dose-dependent manner, with significant reduction at 5 µM and near-complete block at 40 µM BNBZ concentration (**Fig 3C**). Acute inhibition of HK2 activity hence reproduced the KO phenotype, on a timescale that excludes indirect effects or adaptation of cells to long-term HK2 loss.

HK2 has not been linked to mitophagy to date. Our data suggested that this essential rate-limiting glycolysis enzyme is a key player in mitophagy.

### HK2 kinase activity is important for mitophagy regulation

Hexokinase has been studied for 100 years. In 1927, Otto Meyerhoff discovered hexokinase as a yeast-extract factor that stimulated hexose fermentation ^72–74^, and its role in phosphorylating glucose was established in the mid-1930s. Then, hexokinase was characterised to catalyses the first, irreversible and ATP-consuming step of glycolysis, the conversion of glucose to glucose-6-phosphate ^75^. Hexokinase activity is exquisitely regulated by the concentrations of its substrate, glucose, and its product, glucose-6-phosphate, allowing the enzyme to sense the metabolic state of the cell ^76,77^. Mammals comprise multiple hexokinase isozymes (HK1-4, together with the more recently described HKDC1), amongst which HK2 is considered most responsive to changing cellular environments, including cellular signalling, cellular stress and metabolic regulators ^77–80^. As mentioned, HK2 is a HIF1α target gene. Another important feature in relation to our findings, is that a substantial fraction of HK2 resides on the mitochondrial outer membrane bound to voltage-dependent anion-selective channels (VDACs) ^81–83^. Hence, HK2 could plausibly report glucose availability at MOM surfaces, structurally connecting glucose signalling where BNIP3 and NIX accumulate to trigger mitophagy.

We wondered whether HK2 localisation and presence at the mitochondrial surface, or its catalytic function, sustaining glycolysis flux, was the necessary regulatory node for activation of HIF1α-induced mitophagy. We hence performed rescue experiments in HK2 KO HeLa cells, expressing a localisation mutant, HK2Δ20, lacking the N-terminal mitochondrial localisation signal (MLS) (**Fig 4A**). Hexokinase 2 possesses two catalytic domains in N- and C-domains, both of which bind and phosphorylate glucose in HK2 ^84^. We utilised a set of double-mutants: S155/603A and S340/788A inactivate catalytic activities in both domains simultaneously and D209/657A prevent glucose-binding to either catalytic centre ^85–89^ (**Fig 4A**).

**Figure 4.**
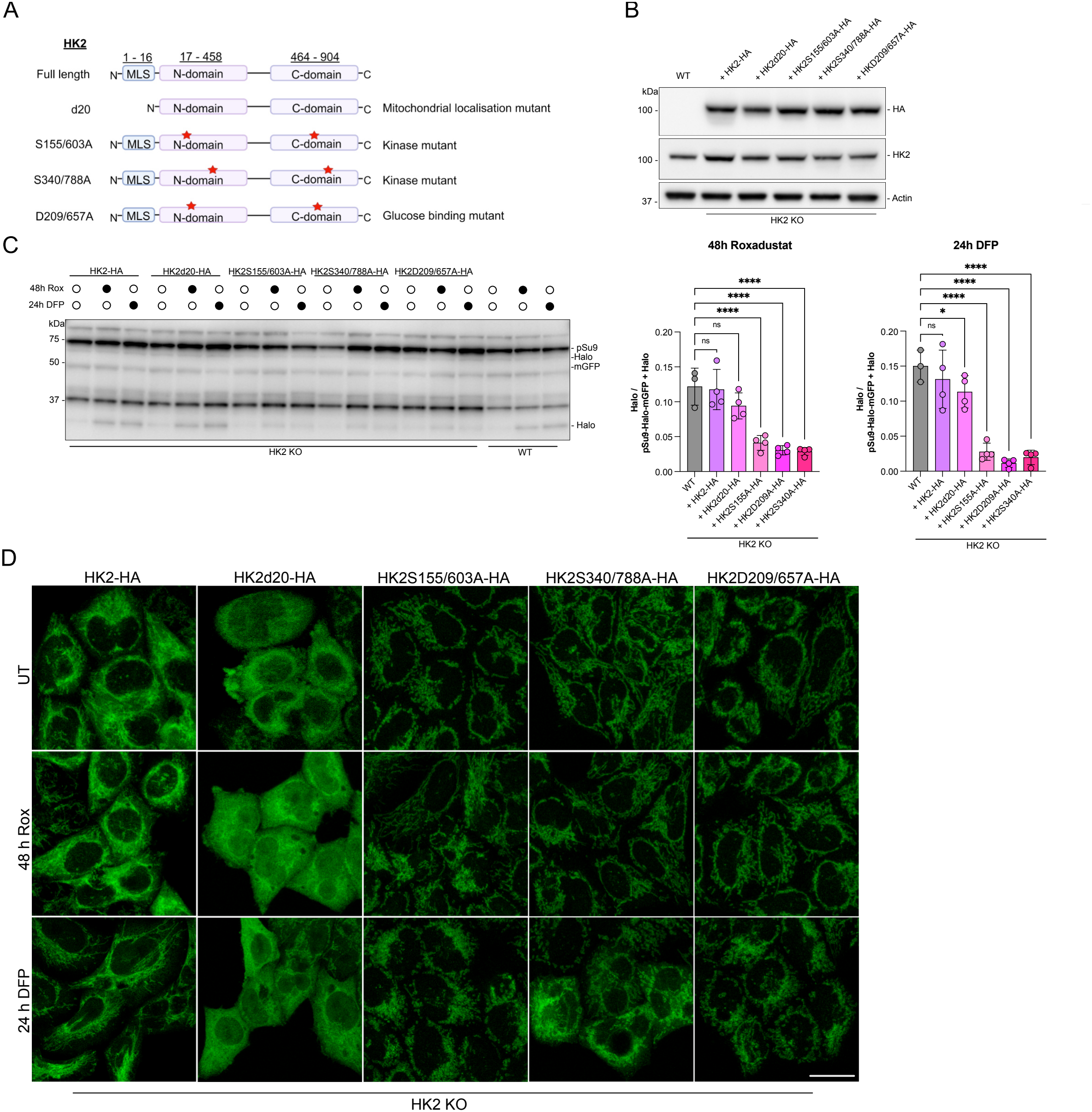
Kinase activity, but not mitochondrial localisation, is essential HK2s role in HIF1α-induced mitophagy. **A** Schematic of the domain organisation of the HA-tagged HK2 variants used for reconstitution. Full-length HK2 comprises an N-terminal mitochondrial localisation sequence (MLS, residues 1 – 16), an N-domain (17 – 458) and a C-domain (464 – 904). HK2Δ20 lacks the MLS. HK2 S155/603A and HK2 S340/788A carry kinase inactivating mutations in both catalytic halves; HK2 D209/657A is deficient in glucose binding. Asterisks mark the substituted residues. **B** Representative immunoblots from HK2 KO HeLa cells stably reconstituted with the indicated HA-tagged HK2 variants, probed for HA, HK2 and actin. **C** Mitophagy shown as pSu9-Halo-mGFP processing in HK2 KO HeLa reconstituted with the indicated HK2 variants, left untreated (UT) or treated with Roxadustat (80 µM, 48 h) or DFP (1 mM, 24 h). WT cells are shown for reference. Representative immunoblot (left) with quantification for Roxadustat (centre) and DFP (right). **D** Representative confocal images of HK2 KO HeLa reconstituted with the indicated HA-tagged HK2 variants, left untreated (UT) or treated with Roxadustat (80 µM, 48 h) or DFP (1 mM, 24 h). Scale bar = 10 µm. Co-staining with mitochondrial HSP60 is shown in **Fig. EV4A**. *Data information:* Data are mean ± SD of n = 3 independent biological replicates. Significance was assessed by One-Way ANOVA with Fisher’s LSD test, ns = not significant; *P < 0.05;****P < 0.0001

All mutants were expressed as HA-tagged proteins in HK2 KO cells, to levels close to endogenous amounts (**Fig 4B**). Using the mitochondrial matrix protein HSP60 as a marker in imaging experiments, we confirmed that full-length HK2 and kinase domain mutants localised to mitochondria, whereas HK2Δ20 was diffusely cytosolic (**Fig 4C, Fig EV 4**). Notable amounts of HK2Δ20 still localised to mitochondria after Roxadustat or DFP treatment (**Fig 4C**).

Full-length HK2 restored mitophagy in HK2 KO HeLa cells to WT levels (**Fig 4D**), but importantly, all three catalytically compromised mutants failed to restore mitophagy (**Fig 4D**). Interestingly, HK2Δ20 rescued mitophagy to the same extent as full-length HK2 after Roxadustat treatment, and only marginally less after DFP treatment (**Fig 4D**). These experiments established that the initial localisation/association of HK2 at mitochondria is not crucial for mitophagy induction. Instead, it is indeed glucose phosphorylation, and, potentially, glycolysis flux via HK2, that licenses mitophagy to proceed upon HIF1α-mediated BNIP3 and NIX accumulation (**Fig 4D**).

### Hierarchical relationships between glucose, HK2, and mitophagy receptors

HIF1α-induced mitophagy required glucose and HK2 activity, and was also enhanced by an increase in receptor abundance, however the hierarchy of importance of these separate HIF1α-stimulated events remained unclear. We reverted to glucose replacement experiments, and considered different scenarios of receptor abundance in HIF1α-induced mitophagy induction, comparing WT and PPTC7 KO cells (**Fig 5A**). In WT cells, as shown already in **Fig 1D**, Roxadustat or DFP induced mitophagy in presence of glucose, which was abolished in absence of glucose. As expected, PPTC7 KO cells showed high basal mitophagy in glucose media ^33–36,38^, which was further increased by Roxadustat or DFP (**Fig 5A**), correlating with increased BNIP3 and NIX abundance (**Fig 3A**). This is interesting, as it indicates a high dynamic range for inducible mitophagy flux, which is maximal in our studies in absence of PPTC7 with Roxadustat or DFP treatment (**Fig 5A**).

**Figure 5.**
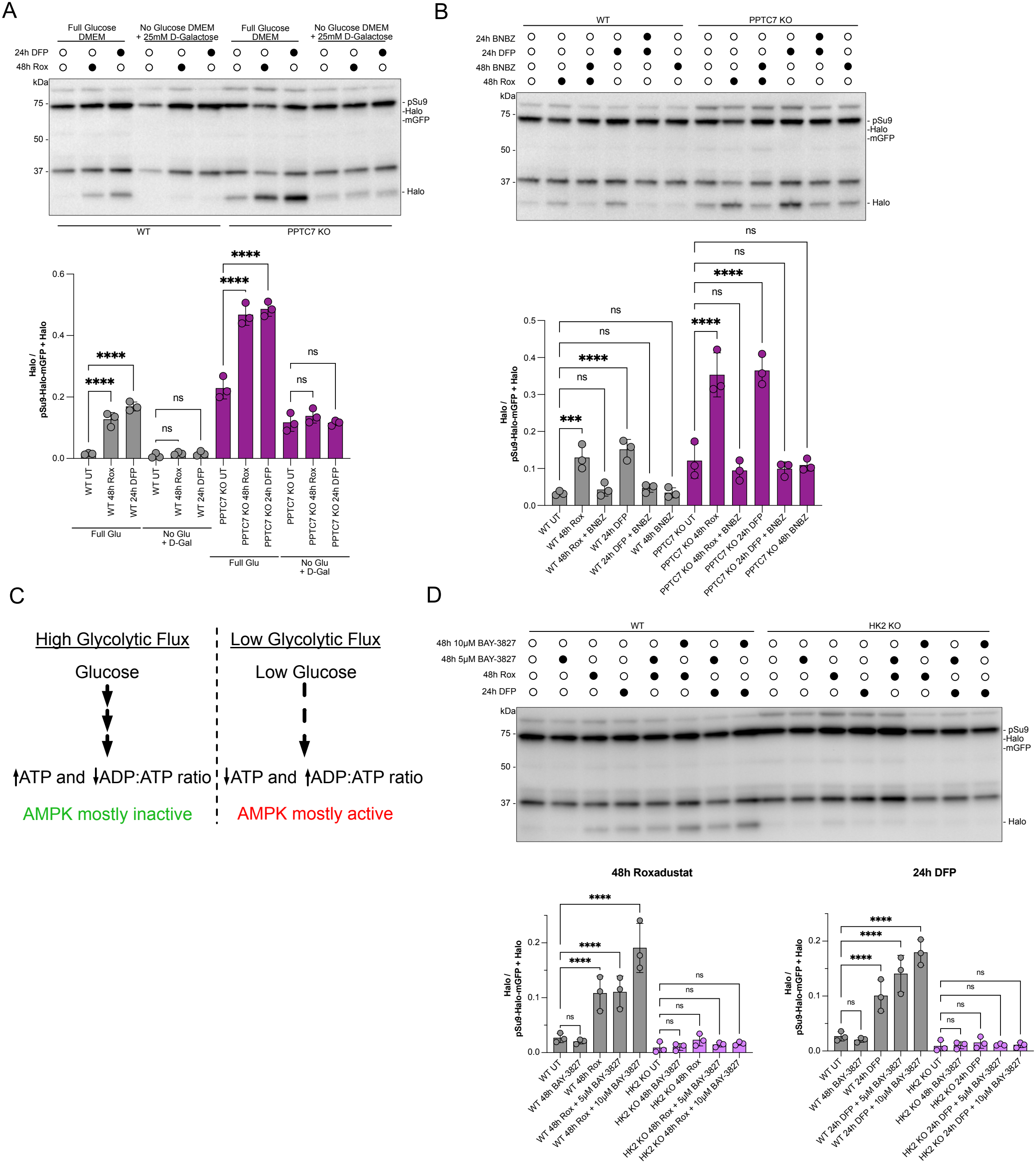
Hexokinase 2 is required for HIF1α-induced mitophagy when receptors are already abundant. **A** Mitophagy shown as pSu9-Halo-mGFP processing in WT and PPTC7 KO cells in full glucose DMEM or glucose-free DMEM plus 25 mM D-galactose, left untreated or treated with Roxadustat (80 µM, 48 h) or DFP (1 mM, 24 h). Representative immunoblot (upper) with quantification (lower). **B** Mitophagy shown as pSu9-Halo-mGFP processing in WT and PPTC7 KO cells treated with Roxadustat (80 µM, 48 h) or DFP (1 mM, 24 h), with or without BNBZ (40 µM). Representative immunoblot (upper) with quantification (lower). **C** Schematic relating glycolytic flux to AMPK activity. High glycolytic flux maintains ATP and a low ADP:ATP ratio, leaving AMPK largely inactive; low glucose lowers ATP and raises the ADP:ATP ratio, activating AMPK. **D** Mitophagy shown as pSu9-Halo-mGFP processing in WT and HK2 KO HeLa cells, treated with Roxadustat (80 µM, 48 h) or DFP (1 mM, 24 h) in the presence or absence of the AMPK inhibitor Bay-3827 at 5 or 10 µM, or with Bay-3827 alone for 48 h. Cells receiving the Bay-3827 treatment were pre-treated at indicated concentrations for 30 min. Representative immunoblot (upper) with quantification for Roxadustat (lower left) and DFP (lower right). *Data information:* Data are mean ± SD of n = 3 independent biological replicates. Significance was assessed by One-Way ANOVA with Fisher’s LSD test, ns = not significant; ***P < 0.001; ****P < 0.0001.

Strikingly, without glucose, PPTC7 KO cells show no response to Roxadustat or DFP (**Fig. 5A**). In this case, receptors are abundant but glycolytic flux is absent, strongly suggesting that glucose signalling is upstream of receptor level modulation.

These results phenocopy experiments using HK2 inhibition. In both WT and PPTC7 KO cells, BNBZ abolished the Roxadustat or DFP induced mitophagy increase, dampening mitophagy flux to untreated levels (**Fig 5B**). The elevated basal mitophagy in PPTC7 KO cells is still observed, sustained by receptor hyperaccumulation. Also, HK2 accumulation by HIF1α signalling, is identical, independently of metabolic carbon source, or presence of PPTC7 (**Fig EV 5A**). These results show that the HIF1α governed increase in mitophagy required hexokinase activity, again placing HK2 activity upstream of BNIP3/NIX accumulation.

AMP activated kinase, AMPK, is a known regulator of mitophagy ^90^. Active AMPK phosphorylates ULK1, which sequesters ULK1, inhibiting initiation of NIX-dependent mitophagy ^91^.^91^ A fall in glycolytic flux activates AMPK, and conditions such as here used glucose-free D-galactose medium, low glucose or HK2 loss would be expected to activate AMPK, potentially explaining the observed decrease in HIF1α-induced mitophagy. We hence tested the role of AMPK in our system, using the selective ATP-competitive AMPK inhibitor BAY-3827 at published working concentrations ^92,93^.

In WT cells, BAY-3827 alone did not induce mitophagy, but co-administration with Roxadustat or DFP increased mitophagy flux in a dose-dependent manner, roughly doubling it at 10 µM (**Fig 5D**). AMPK activity therefore appears to restrain HIF1α-induced mitophagy. Importantly, in HK2 KO cells, BAY-3827 was unable to rescue mitophagy, which remained at baseline with or without Roxadustat or DFP, and with or without AMPK inhibition (**Fig 5D**). Therefore, HK2 appears to act either upstream of, or in parallel with, AMPK-mediated mitophagy regulation; the here described requirement for HK2 for mitophagy cannot be solely explained by its role in AMPK inactivation.

### Mitophagy is accompanied by an HK2-dependent shift towards glycolysis

So far, we established two new components in HIF1α-mediated mitophagy, glucose and HK2, and showed that without glucose, mitochondria are not degraded upon HIF1α induction. This supports a glycolysis-dependent metabolic licensing step. Physiologically, this would suggest a metabolic switch, in which HK2-dependent glycolysis acts as a metabolic checkpoint, ensuring that glycolytic metabolism increases before mitochondria are eliminated through mitophagy. Loss of HK2 would disrupt this coordination and consequently impair mitophagy.

We utilised Seahorse technology ^94,95^ in WT and HK2 KO cells (**Fig 6, Fig EV 6**) to assess OXPHOS, measuring cellular oxygen consumption rate (OCR) by tracking the depletion of dissolved oxygen over time (Fig EV 6A). Secondly, we assessed glycolysis, measuring extracellular acidification rate (ECAR) via tracking free proton release and pH fluctuations as a time resolved proxy for glycolytic lactate export (Fig EV 6A) ^94,95^. Measurements were collected in media with 25 mM glucose, and glucose-free media with 25 mM glucose or D-galactose as a carbon source. Cells were treated either for 48 h with Roxadustat, or for 24 h with DFP.

**Figure 6.**
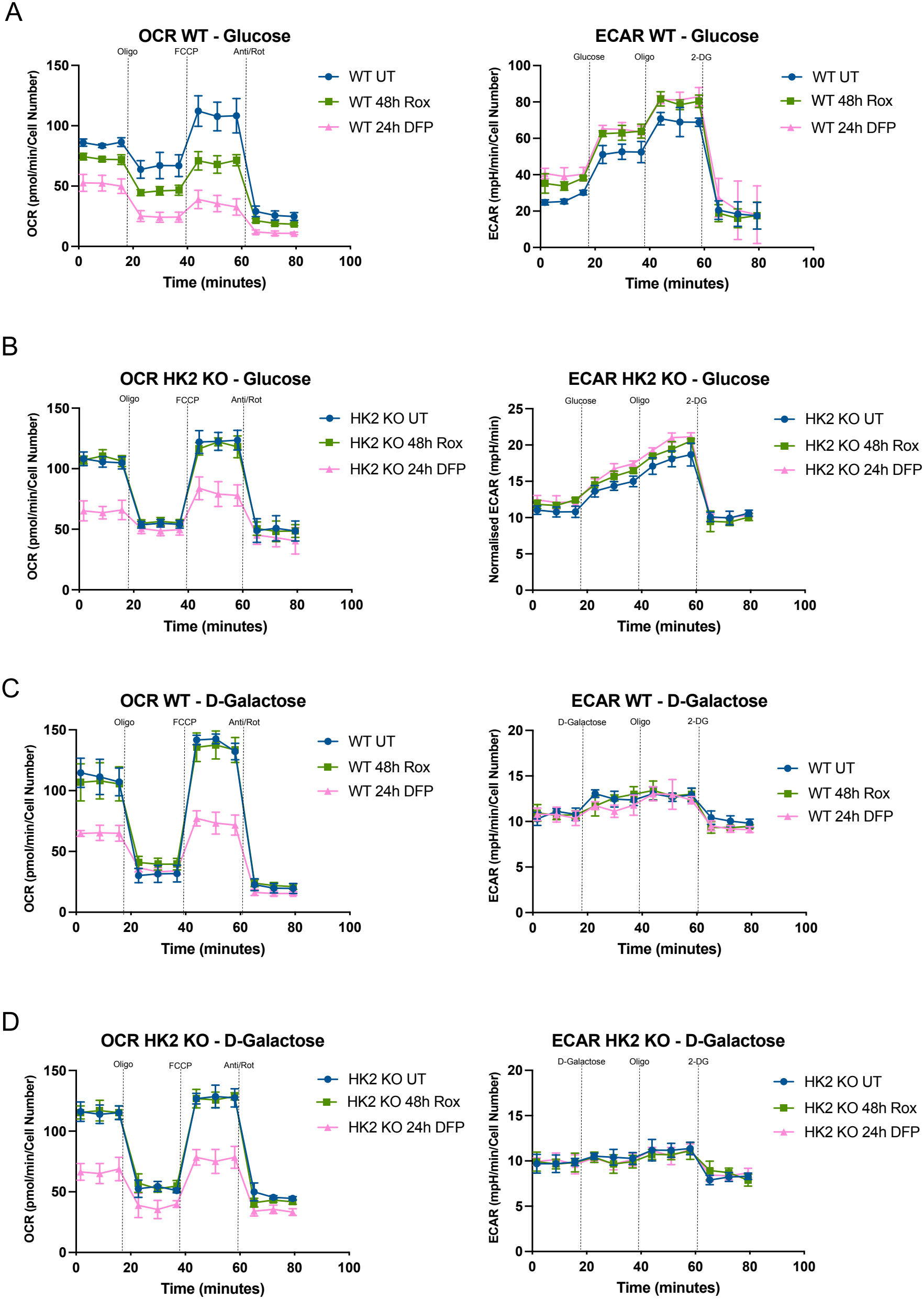
HK2 is required for the metabolic reprogramming that accompanies HIF1α-induced mitophagy. **A-D** Oxygen consumption rate (OCR) and extracellular acidification rate (ECAR) of WT and HK2 KO HeLa cells, left untreated (UT) or treated with Roxadustat (80 µM, 48 h) or DFP (1 mM, 24 h). All readings are relative to cell number. Shown are respirometry traces for WT and HK2 KO HeLa cells in glucose (**A, B**) or D-galactose-based (**C, D**) medium. OCR traces show sequential injection of oligomycin, FCCP and antimycin A/rotenone; ECAR traces show sequential injection of glucose or D-galactose, oligomycin and 2-deoxyglucose. See **Methods** for details. Quantification and graphical overview of OCR and ECAR are shown in **Fig EV6**. *Data information:* Data are mean ± SD of m = 5 technical replicates from one representative experiment of n = 3 independent biological replicates.

**Figure 7.**
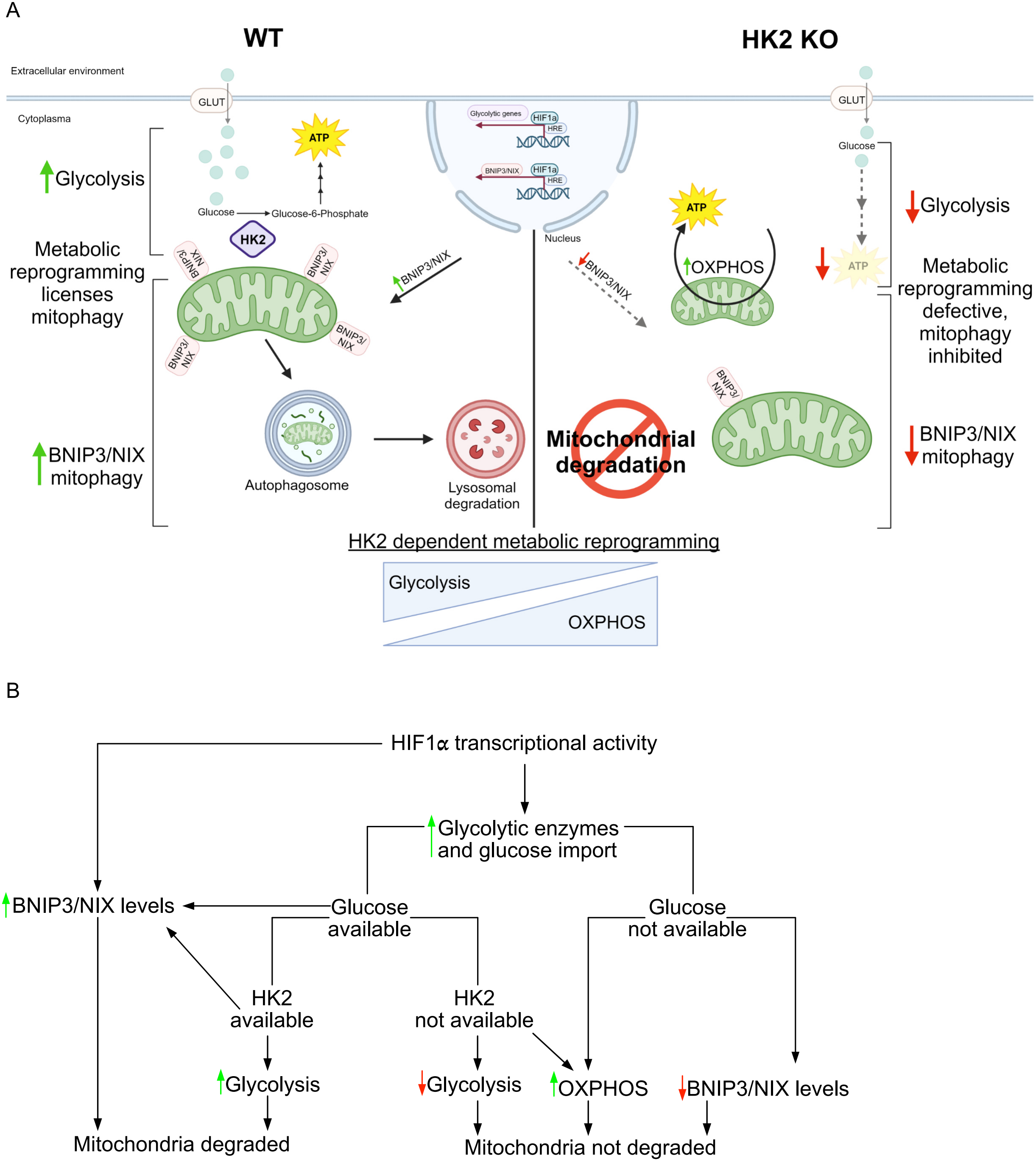
Model of metabolic control in HIF1α-induced mitophagy. **A** Stabilised HIF1α occupies hypoxia response elements (HREs), triggering transcription of glycolytic genes, as well as BNIP3 and NIX. In WT cells (left), glucose taken up through GLUT transporters is phosphorylated by HK2 to glucose-6-phosphate, raising glycolytic flux and glycolytic ATP production. This metabolic reprogramming is permissive for mitophagy: BNIP3 and NIX accumulate on the mitochondrial outer membrane, triggering mitophagy and lysosomal degradation. In HK2-KO cells (right), glucose is still taken up but cannot be committed to glycolysis; glycolytic ATP production decreases and cells remain reliant on oxidative phosphorylation. The handover from OXPHOS to glycolysis does not occur, BNIP3 and NIX fail to accumulate on mitochondria despite unchanged HIF1α stabilisation, and mitochondrial degradation is blocked. The reciprocal shift between glycolysis and OXPHOS that accompanies HIF1α induction is HK2-dependent. Green arrows denote increases and red arrows decreases; dashed arrows denote reduced flux. **B** HIF1α transcriptional activity has two outputs that are vital for HIF1α-mediated mitophagy: induction of BNIP3 and NIX, and induction of the glycolytic enzymes and glucose transporters. Whether these outputs are converted into mitophagy is then decided at two successive points. Where glucose is available, BNIP3 and NIX accumulate, and provided HK2 is present to start the catabolism of glucose, glycolysis rises and mitochondria are degraded; HK2-dependent flux also feeds back on receptor levels, ultimately licensing BNIP3/NIX-mediated mitochondrial degradation. Where HK2 is absent despite glucose being present, mitochondria are not degraded. Where glucose is unavailable, cells remain dependent on oxidative phosphorylation, BNIP3 and NIX fail to accumulate, and mitochondria are again not degraded. This highlights a potential prerequisite for metabolic reprogramming mediated by glucose availability and HK2 activity to license HIF1α mediated mitophagy. Green arrows denote increases; red arrows denote decreases.

In WT cells grown in glucose media, OCR and ECAR showed expected qualitative profiles ^96,97^, and treatment with Roxadustat or DFP significantly lowered both OCR and increased ECAR, indicative of the known shift to glycolysis upon hypoxia induction (**Fig 6A-B**, **Fig EV 6B-C**). The Roxadustat induced decrease in OCR is potentially indicative of mitochondrial turnover, facilitated by the metabolic shift towards glycolysis as the main source of ATP generation. DFP treatment lowered OCR severely (**Fig 6A, Fig EV 6B**). Iron chelation inhibits the Fe-S-dependent respiratory complexes directly, accounting for the significant drop in OCR; the respiratory decline with DFP likely reflected a combination of disrupted electron transfer and mitochondrial clearance in all Seahorse experiments.

In untreated HK2 KO cells with glucose, OCR was indistinguishable from WT cells, and, strikingly, did not respond to Roxadustat treatment. Hence, despite HIF1α induction of glycolytic enzymes and receptors by Roxadustat, there is no decrease in OXPHOS (**Fig 6A-B, Fig EV 6B-E)**, consistent with absence of mitochondrial degradation (e.g. **Fig 3B**). DFP treatment affected OCR also in the HK2 KO cells, due to inducing defects in the electron transport chain, as explained above (**Fig 6A-B, Fig EV 6B)**. HK2 deletion severely blunted ECAR profiles due to disruption of the first catabolic step in glycolysis (Fig 6B, Fig EV 6C). In HK2 KO cells, ECAR profiles did not significantly change with Roxadustat or DFP-induced transcription of HIF1α-dependent glycolytic enzymes (**Fig 6B, Fig EV 6C**), underlining the importance of HK2. Together, these observations point towards a defect in the metabolic hand-over in HK2 KO cells. ECAR remains low, reflecting loss of the first step of glycolysis, and OCR is maintained rather than falling as it does in WT cells; mitophagy is blocked in the same cells under the same conditions. These defects coincide; experimental restraints prevent delineation of a time resolved hierarchy. It is tempting to speculate, that in WT cells under these glucose-rich conditions, glycolysis takes over energy production, and HIF1α-induced mitophagy is permitted, and ensues.

We next repeated the Seahorse OXPHOS and glycolysis measurements in glucose-free, D-galactose based media, to reconcile the observation that HIF1α-mediated mitophagy requires glucose (**Fig 1D**). Now, WT cells showed identical OCR in untreated and Roxadustat treated conditions, and strikingly, displayed identical OCR profiles as HK2 KO cells in D-galactose and glucose-based media (**Fig 6B-D, Fig EV 6 D**). The absence of respiratory decline following Roxadustat treatment in both WT and HK2 KO cells in D-galactose based media indicated the absence of mitochondrial turnover, and the absence of a HIF1α-induced metabolic handover from OXPHOS to glycolysis (**Fig 6C,D, Fig EV 6 D**). As before, DFP treatment lowered OCR significantly in WT and HK2 KO cells in D-galactose based media (**Fig 6C,D, Fig EV 6 D**). The DFP respiratory decline is therefore measurable where no mitochondria are being cleared, as evidence of the pleiotropic iron chelation property of DFP treatment mentioned above.

As expected, glycolysis was markedly reduced in both WT and HK2 KO cells cultured in D-galactose based media, with or without Roxadustat or DFP treatment (**Fig 6C,D, Fig EV 6E**). D-galactose is metabolised through the Leloir pathway, requiring sequential action of galactose mutarotase, galactokinase, galactose-1-phosphate uridylyltransferase and phosphoglucomutase before entering glycolysis as glucose-6-phosphate ^98^. The sequential processing of D-galactose sidesteps the requirement for hexokinase, yet at a lower rate and requiring more ATP, compared to glucose processing. Hence, in D-galactose-driven glycolysis, ECAR is correspondingly low, indicative of low lactate production and by proxy low ATP generation through glycolysis, and cells depend on oxidative phosphorylation, and mitochondria, to sustain their energy levels ^99–102^.

Together, the Seahorse experiments assessing metabolic states in cells, appear to be consistent with our hypothesis that cells employ metabolic licensing, to safeguard energy production before engaging in mitochondrial clearance. Indeed, HK2 KO or culturing cells in D-galactose media, result in defective mitophagy with similar metabolic features. The important roles of HK2, glucose, and glycolysis in HIF1α-induced mitophagy suggest that metabolic reprogramming may in fact be a prerequisite for receptor mediated mitophagy.

## Discussion

We here show that glucose flux entering glycolysis through HK2 activity, must be present for HIF1α mediated mitophagy to commence. The glucose requirement is not for a carbon source as such: D-galactose and pyruvate, which enter metabolism downstream of hexokinase, fail to substitute for glucose; also, the dose-response to glucose is switch-like rather than proportional. It hence appears that glucose phosphorylation is a licensing event, which ensures that mitochondrial degradation only commences when an alternative ATP source is demonstrably available. This metabolic regulatory switch is established through HIF1α mediated transcriptional activation, which induces GLUT1 and HK2, as well as BNIP3 and NIX.

### Receptor abundance at mitochondria: necessary but not sufficient

Our data at least partially explain a conundrum in the BNIP3/NIX field. It was long assumed that BNIP3/NIX receptor abundance, is the rate-determining variable in receptor-mediated mitophagy ^30,35^. We here show that receptor abundance indeed scales with mitophagy, but only in presence of abundant glucose, typically not a limiting factor in tissue culture. In fact, we here show that receptor abundance is necessary but not sufficient. In PPTC7 KO cells, where BNIP3 and NIX hyperaccumulate, HIF1α-induced mitophagy is maximal in our studies. Strikingly, in this setting, HIF1α-induced mitophagy completely collapses without glucose or without HK2 activity. This places glucose and HK2 activity upstream of receptor abundance.

These findings are at first sight at odds with proposed models, in which BNIP3/NIX-mitophagy was proposed to trigger the switch to glycolysis in development. During mouse retinal ganglion cell differentiation, local hypoxia induces NIX abundance to clear mitochondria, leading to a metabolic shift towards glycolysis ^26^. NIX-deficient retinas show reduced expression of HK2, and the authors concluded that mitophagy is upstream of glycolysis. NIX/BNIP3 deletion does not affect HK2 levels in our cell system, which could point to cell-, tissue-, or developmental stage-specific effects. However, our data suggests a reciprocal dependency: glycolytic flux through HK2 is required for mitophagy receptors to efficiently accumulate upon HIF1α signalling; once the metabolic switch from OXPHOS to glycolysis is activated, BNIP3 and NIX accumulate to drive mitophagy.

### Role(s) of HK2-produced metabolites versus HK2 scaffolding

We show that HK2 activity, rather than initial mitochondrial localisation, is important to enable HIF1α-dependent mitophagy. It remains unclear, whether and how a diffusible metabolite is involved in mitophagy, or whether the flux of glycolysis acts as a rheostat for mitophagy induction. The metabolite produced by HK2 is glucose-6-phosphate, and the glucose dose-response saturates near 5 mM glucose, rather than scaling with glycolytic capacity up to 25 mM glucose ^87^. Downstream metabolites such as pyruvate, which supports oxidative ATP production without passing through hexokinase, cannot sidestep the need for glucose in overcoming HK2 loss. Hence, we propose that the regulator might be the presence of (a) metabolite(s) rather than outcome of a metabolic pathway (ATP production), that enables mitophagy. Cells cultured in D-galactose generate glucose-6-phosphate through the Leloir pathway ^87^, yet mitophagy is nonetheless blocked. Perhaps the rate of glucose-6-phosphate production (high via glycolysis, lower via Leloir pathway) matters more than its presence. Alternatively, the signal could lie further downstream, such as in hexosamine biosynthetic pathways, in the pentose phosphate pathway, or in NADPH-dependent redox signalling ^88,89^. Future work will need to address these possibilities.

Cytosolic HK2 is able to rescue the mitophagy defect in HK2 KO cells, suggesting that its anchoring in the MOM is not strictly required. Moreover, HK2 inhibition, or HK2 inactivating mutants, phenocopy HK2 loss, strongly indicating that HK2 activity is the driving force for the observed glucose requirement in HIF1α-induced mitophagy.

However, it remains possible that HK2 plays a scaffolding role, coordinating events on the surface of the MOM more directly. HK2 indeed seems to coexist with BNIP3, NIX, and their regulatory complexes including FBXL4/PPTC7 ^29,31,33–36,88^, and TMEM11/ARMC1 ^38,39^, on the MOM prior to mitophagy. NIX and BNIP3, upon mitophagy induction, form additional complexes with the autophagy machinery, including direct interactions with WIPI-family proteins to recruit the ULK1 complex ^20,21^. A curious finding for which we have no mechanistic explanation, was the loss of BNIP3/NIX protein levels in HK2 KO (**Fig 3A** and **Fig EV 2D**), or upon glucose depletion in HeLa or HDF cells (**Fig EV 1F and I**). This could point to unappreciated crosstalk between HK2, HK2 activity, and the receptor degradation machinery via FBXL4/PPTC7. Whether and how any of these complexes directly bind HK2 on the MOM, or indeed whether these complexes respond in some way to metabolite concentration gradients in their environment, will be a fascinating future question. The recent rise of metabolites as molecular glues ^89^ lends some support to this hypothesis.

### Interplay with and role of AMPK

Longo *et al*. have shown that AMPK activation is sufficient to block NIX-dependent mitophagy, by phosphorylating ULK1 at Ser556 and Ser694, and subsequent 14-3-3 binding sequesters the ULK1 and prevents mitophagy initiation ^77^. Galactose, low glucose and acute hexokinase inhibition all lower glycolytic flux, and each would be expected to activate AMPK ^90^. However, we found that inhibiting AMPK with BAY-3827 in HK2 KO cells did not relieve the mitophagy block, and degradation of mitochondria remained low, even with the addition of HIF1α stabilisation. In the absence of HK2, inhibiting AMPK activity is therefore not sufficient to drive mitophagy. We conclude, that HK2 either acts upstream of AMPK, or in parallel to AMPK inhibition, to allow cells to commit to HIF1α-induced mitophagy.

### PINK1/Parkin mitophagy

HIF1α-induced receptor-mediated mitophagy by BNIP3 and NIX, operates in parallel with PINK1/Parkin mitochondrial-damage induced mitophagy ^3,90^. While PINK1/Parkin mitophagy is thought to clear damaged mitochondria, BNIP3/NIX-mediated mitophagy clears mostly intact mitochondria ^8,9^. Recent works have highlighted that these parallel systems can substitute for each other ^59^, and that there is significant, unappreciated crosstalk between mitophagy pathways ^91^. Indeed, this may extend to HK2, which had been implicated in PINK1/Parkin dependent mitophagy, in a variety of ways. HK2 activity was initially suggested to be required for Parkin recruitment to depolarised mitochondria ^92^. Confusingly, in cardiomyocytes, HK2 was reported to dissociate from the MOM to enable Parkin recruitment, enabling mitophagy, without depolarisation, without PINK1, and in a HK2-localisation dependent manner ^93^. The most recent report identified a glucose-dependent complex between HK2 and PINK1 upon mitochondrial damage in astrocytes ^94^. The role of HK2 in PINK1/Parkin dependent mitophagy is hence not clear, and requires further study, but it will be worth exploring whether PINK1/Parkin mitophagy is also under metabolic control.

### Limitations of this study, conclusion, and outlook

Several limitations should be stated. The work rests on pharmacological pseudohypoxia rather than true low oxygen; confirming the proposed licensing step under hypoxia, and *in vivo*, will be a focus of future work. D-galactose medium forces oxidative metabolism but also alters nucleotide sugar pools, which is somewhat mitigated in the glucose titration experiment, but cannot be excluded as a confounding factor. It is worth noting that Seahorse measurements, a common assessment of metabolic pathways in cells, yielded results that could be expected from the literature.

Still, we believe we have uncovered a previously unrecognised metabolic licensing step upstream of HIF1α-induced mitophagy (**Fig 6A**). Previous models suggested that HIF1α-induced BNIP3/NIX receptor abundance was rate-limiting in receptor-mediated mitophagy through degradation of the receptors, whereas our data supports the uncovering of activation factor(s). We here show an essential role of glucose, HK2 and glycolysis, as a more upstream licensor of mitophagy, with switch-like properties. We hypothesise that this system has evolved to assess energy availability prior to mitochondrial clearance (**Fig 6B**): in presence of glucose, a metabolic switch to glycolysis is possible, and mitochondria can be safely removed; in absence of glycolysis, mitochondria are not degraded despite HIF1α-signalling, and continue to meet the cellular energy demand.

We believe that our model highlights new interconnectivity between metabolism and mitochondrial degradation worth exploring both academically and also, potentially, pharmaceutically. Mitophagy activators have been heralded as potential disease-modifying therapeutics especially in neurodegenerative diseases such as Parkinson’s disease. Understanding metabolic cues and requirements to enable or disable mitophagy, seems paramount to achieve effective patient outcomes.

## Materials and Methods

### Cell culture

HeLa cells, HepG2 cells and primary human dermal fibroblasts (HDF cells) were maintained in high-glucose DMEM (Gibco, 25 mM glucose) supplemented with 10 % (v/v) FBS, 25 mM HEPES (Thermo Fisher) and 1 % (v/v) penicillin/streptomycin, at 37 °C in 5% CO₂. Lines were confirmed mycoplasma-free monthly.

For glucose-replacement experiments, cells were washed 3x times in 1x PBS and transferred to glucose-free DMEM (Gibco) supplemented with dialysed FBS (Gibco) and one of the listed alternative carbon sources: 25 mM D-galactose (Sigma); glucose (Sigma) at 0.5, 1, 5, 10, 15, 20 or 25 mM; or 1 mM sodium pyruvate (Sigma). Cells were adapted to replacement medium for 1 h before treatment.

### Generation of knockout cell lines

Knockouts were generated in HeLa cells by CRISPR-Cas9 as previously described ^103^ using guide RNAs targeting for *BNIP3 (TTCAGCAATAATGGGAACGG)*, *BNIP3L*/*NIX (TCAGGACAGAGTAGTTCCAG)*, *PPTC7 (CCAGGAAGCCTGAATCGCCC)*, *FBXL4 (TGGACTACCTCTGCATTGAG)*, *HK2 (GTCTACATAAGACCGTGCGG)* and *HIF1α (TTGTCCTTTAGTAAACACTA)*. PspCas9(BB)-2A-GFP vector carrying the guides were transfected into the cells with X-tremeGENE 9 overnight and single cells that were GFP positive were sorted by FACS. Single colonies were expanded and collected for screening by immunoblotting for the loss of the targeted protein. Further, gene editing was detected using Sanger sequencing. Synthego ICE CRISPR Analysis Tool was used to compare the sequencing data from the unedited and the edited cells, allowing for the identification of gene edits in the KO cells.

### Plasmids and stable lines

The mitophagy reporter pMRX-IB-pSu9-HaloTag7-mGFP was previously described (Yim et al., 2022, Addgene, no. 184905. pCHAC-mt-Keima (Addgene #72342) was a kind gift from Richard Youle and pAC150-mt-KeimaXL was a kind gift from Wade Harper (Ordureau, A. *et al.* ^104^). HA-tagged HK2 constructs were made for this study, full-length, HK2Δ20, S155A/S603A, S340A/S788A and D209A/D657A, were cloned into the lentiviral vector backbone pLVV-CMV-PGK-BSD and verified by whole plasmid sequencing. Reporters and constructs were introduced by retroviral or lentiviral transduction into host cells. Briefly, the retroviral or lentiviral vector and retroviral or lentiviral packaging plasmids were transfected into HEK293T cells using Lipofectamine LTX (Thermo Fisher Scientific) for 15 h according to manufacturers protocol. The following day, the transfection mix was replaced with full growth DMEM. After 24 h incubation, the supernatant containing the secreted virus was collected, filtered and used to infect the target cells for 24-48 h. Cells were then selected either with blasticidin at 10 μg/ml for 7 days, or sorted via FACS.

### Compound treatments

Roxadustat (Rox, HY-13426, MedChem Express) was used at 80 µM for 48 h. Deferiprone (DFP, HY-B0568, MedChem Express) was used at 1 mM for 24 h. Benitrobenrazide (BNBZ, HY-134929, MedChem Express) was used at 1, 5, 20 and 40 µM, co-administered with Roxadustat for 48 h or with DFP for 24 h, supplemented with 10 µM QVD (HY-12305, MedChem Express). Roxadustat and BNBZ were dissolved in DMSO, DFP was dissolved in sterile water, and vehicle controls (referred to as untreated/UT) received an equal final solvent concentration.

### HaloTag processing mitophagy assay

Cells expressing pMRX-IB-pSu9-HaloTag7-mGFP were labelled with HaloTag TMR ligand (G8251, Promega) at 50 nM for 20 min. Thereafter, the ligand was washed out 3x with 1x PBS and the respective treatments were added to the cells. The cells were processed for immunoblotting with Halo antibody (Promega), and the mitophagic flux was quantified as the ratio Halo / (pSu9-Halo-mGFP + Halo), using the densitometry tool in Image Lab (Biorad).

### mt-Keima and mt-KeimaXL assays

pCHAC-mt-Keima-expressing cells were imaged live on a Leica Stellaris SP8 confocal microscope, 40x objective, with excitation at 440nm (neutral) and 555 nm (acidic) and emission collected at 620 nm. Mitophagy was quantified as the summed 555 nm-positive volume per cell number within the region of interest. Region of interest was picked to show 15-20 cells to keep cell count consistent. PAC150-mt-KeimaXL cleavage was assessed by immunoblot against anti-Keima (MBL Life Science) and quantified as cleaved mt-KeimaXL/(full-length mt-KeimaXL + cleaved mt-KeimaXL).

### Immunoblotting

Cells were washed with 1x PBS, harvested using cell scrapers and lysed in 1x LDS sample buffer (Life Technologies) containing 100 mM dithiothreitol (DTT, Sigma). Samples were heated at 99 °C while shaking at 1500 rpm for 10 min. Approximately 30-50 μg of protein per sample was analysed by 4-12 % Bis-Tris gels (Life Technologies) according to manufacturer’s instructions. Gels were electro-transferred to polyvinyl difluoride membranes (PVDF) via semi-dry transfers (BioRad). The PVDF membranes were washed 3x in 1 x PBS/Tween (0.05%), blocked in 5% low-fat milk, washed again 3x in PBS/Tween and incubated at 4° C over night with the one of the following primary antibodies HK2 (Rabbit, 2867, Cell Signaling Technology), BNIP3 (Rabbit, 3769, Cell Signaling Technology), NIX (Rabbit, 12396, Cell Signaling Technology), PPTC7 (Rabbit, NBP190654, Novus Biologicals), HIF1α (Mouse, sc-13515, SantaCruz), HA (Rabbit, 3724, Cell Signaling Technology), Halo (Mouse, G9211, Promega), Keima-Red (Mouse, M182-3M, MBL Life Science), ATP5a (Rabbit, 18023, Cell Signaling), VCP (Rabbit, 2648, Cell Signaling Technology), actin (Mouse, MAB1501R, Millipore). The following day, primary antibodies were removed and the membranes washed 3x in 1x PBS/Tween (0.05%) before incubation with suitable HRP-conjugated secondary antibodies (Anti-Rabbit IgG HRP-linked, 7074 Cell Signaling Technology, anti-mouse IgG HRP-linked, 7076 Cell Signaling Technology) for 1 h. The membranes were washed again 3x PBS/Tween and developed with ECL (BioRad) and detected on a ChemiDoc Imager (BioRad).

### Mitochondrial isolation

Cells were harvested by scraping into ice-cold PBS, pelleted and stored at -80 °C. The isolation procedure was carried out on ice. After thawing, pellets were resuspended in cold isolation buffer (20 mM HEPES pH 7.6, 220 mM mannitol, 70 mM sucrose, 1 mM EDTA, 0.5 mM PMSF) and disrupted with a dounce homogenizer. Nuclei and intact cells were removed by centrifugation at 800 x g for 5 min at 4 °C. The resulting supernatant was collected and spun at 10’000 x g for 10 min at 4 °C to collect the mitochondrial fraction. Mitochondria were washed 1x in fresh isolation buffer and pelleted again under the same conditions. The supernatant was discarded, and the mitochondria resuspended in storage buffer (10 mM HEPES pH 7.6, 0.5 M sucrose) and kept at -80 °C.

### Mitochondrial outer membrane proteomics

Mitochondria were isolated from UT or DFP-treated cells as described above. The outer membrane surface digestion was adapted from a previous publication ^13^. Briefly, 100 µg isolated mitochondria were resuspended in solution B (see above) and incubated with 0.5 µg trypsin (Promega, 1:200 w/w enzyme to protein) for 2 h at 24 °C, conditions under which only domains exposed on the cytosolic face of the MOM are accessible to the protease. Mitochondria were removed by centrifugation at 20,000 × *g* for 20 min, and the supernatant was centrifuged again at 20,000 × *g* for 10 min to ensure complete removal of residual organelles.

The cleared supernatant, containing proteins and peptides released from the mitochondrial surface, was alkylated and reduced with a final concentration of 10 mM TCEP and 40 mM CAA at 37 °C for 45 min. The samples were then acidified with 12% phosphoric acid and loaded on S-trap rapid universal MS sample prep columns (Protifi) for further processing. Here, the manufacturers protocol was followed. The samples were then digested with trypsin (1:50 w/w enzyme to protein ratio) overnight at 37 °C. Digests were acidified with TFA at a final concentration of 1 %, dried by vacuum centrifugation, reconstituted in 0.1 % TFA and desalted on Pierce C18 StageTips (Thermo Scientific) according to the manufacturers protocol. Eluates were dried a second time and reconstituted in 2 % ACN / 0.1 % FA for mass spectrometry.

### LC-MS parameters

Peptides were separated over a C18 column at 250 nl/min. The analytical gradient was as follows: increased from 2.5% to 12.5% over 1 min, then to 32.5% at 26 min, and to 42.5% at 28 min. The column was washed at 99% and re-equilibrated at 2.5%, resulting in a total run time of 61 min. Data were acquired on an Orbitrap Exploris 480 (Thermo Fisher Scientific) in data-independent acquisition (DIA) mode. MS1 scans were acquired over m/z 380–1000 at a resolution of 120,000, with a normalised AGC target of 300%, a maximum injection time of 32 ms and an RF lens setting of 40%. MS2 spectra were acquired using 43 windows of 14 m/z, overlapping by 1 m/z, across m/z 380–980. Precursors were fragmented by HCD with a normalised collision energy of 27%. MS2 scans were acquired over m/z 145–1450 at a resolution of 15,000, with a normalised AGC target of 2000%, a maximum injection time of 40 ms, and in profile mode.

### Data analysis and statistical processing

Raw DIA data were analysed in Spectronaut v21.1^105^ using the directDIA+ workflow with BGS Factory Settings, except that cross-run normalisation was disabled. The search was performed against the reviewed Homo sapiens proteome (Uniprot, downloaded April 2026, 20416 entries). Trypsin/P was set as the enzyme, allowing up to two missed cleavages. Carbamidomethylation of cystein was set as fixed modification, and methionine oxidation and protein N-terminal acetylation as variable modifications. Precursor and protein identifications were filtered at 1% FDR. Non-proteotypic peptides and precursor identifications with a run-wise posterior error probability (PEP) > 0.1 were excluded. Peptide precursor intensities were log2-transformed, and normalised using cyclic loess implemented in limma R package. Quality control (QC) was performed to assess data completeness, intensity distributions, sample variability and potential outliers. QC metrics included the number of identified peptides and proteins per sample, proportions of missing values, intensity distributions, relative log expression (RLE), principal component analysis (PCA) and multidimensional scaling (MDS). Potential outliers were further evaluated using model residual variability and sample-level quality weights. Samples exhibiting atypical profiles across multiple QC metrics were investigated, with exclusion decisions based on the combined QC evidence.

Protein-level abundances were estimated from peptide precursor intensities using the detection probability curve (DPC) model implemented in the limpa R package. This approach models intensity-dependent detection probabilities and accounts for missing observations probabilistically, without requiring explicit imputation of missing peptide intensities. Total of 6,670 protein abundance estimates and their associated standard errors were subsequently used for differential abundance analysis.

Differential protein abundance was assessed using linear models in limpa/limma, incorporating the protein-level uncertainty estimated by DPC quantification together with sample-level quality weights. Empirical Bayes moderation was applied, P-values were adjusted using the Benjamini–Hochberg method, and proteins with a false discovery rate (FDR) ≤ 0.05 were considered differentially abundant.

### Respirometry

Oxygen consumption rate (OCR) and extracellular acidification rate (ECAR) were measured on a Seahorse XFe96 Extracellular Flux Analyser (Agilent). Sensor cartridges were hydrated overnight in sterile water in a non-CO_2_ incubator at 37 °C, then equilibrated with pre-warmed XF Calibrant for 45-60 min at 37 °C without before port loading. Cells were seeded in full glucose DMEM (25 mM glucose) or glucose depleted DMEM and 25mM D-galactose supplemented, in XFe96 microplates a day before 48 h Roxadustat or 24 h DFP treatment. For the mitochondrial stress test, the Seahorse XF Base Medium (pH 7.4) was supplemented with 10 mM glucose, 2 mM L-glutamine and 1 mM sodium pyruvate, and galactose assay media was supplemented with 10 mM D-galactose and 2 mM L-glutamine, containing neither glucose nor sodium pyruvate. For the glycolysis stress test, cells were assayed in Seahorse XF Base Medium (pH 7.4) supplemented with 2mM L-glutamine for the glucose condition, and without L-glutamine for the galactose condition.

After treatment time as ended, the cells were washed and equilibrated in the respective appropriate assay medium for 1 h at 37 °C without CO_2_, and then washed again to a final volume of 180 μl per well. For the mitochondrial stress test, the assay plate was loaded with different mitochondrial toxins. 10 μM FCCP was loaded in port A, 30 μM oligomycin in port B, and 20 μM antimycin + 10 μM rotenone in port C. For the glycolysis stress test, injections were 10 mM glucose (or 10 mM D-galactose) in port A, 1 μM oligomycin in port B, and 50 mM 2-deoxyglucose in port C.

Basal OCR was taken as reading before the first injection, and maximal OCR reading after oligomycin injection. Glycolysis ECAR value was taken as after the first sugar injection, and glycolytic capacity as the maximum ECAR following oligomycin injection.

Following the completion of the Seahorse assay, cells were fixed with PFA as described below, stained with DAPI and imaged on a widefield microscope (Zeiss Live Cell AxioObserver). The nuclei were counted per well to give a cell number, and all measurements were normalised to this count.

### Immunofluorescence microscopy

Cells were seeded in ibiTreat, polymer bottom 8-well chamber slides (Ibidi), and treated respectively. The cells were then fixed with 4 % PFA in PBS for 15 min, washed 3x with 1x PBS, and permeabilised with 0.1 % Tx100 in PBS for 10 min. Blocking was performed with blocking buffer (3 % goat serum in 0.1 % Tx100/PBS) for 15 min. Samples were incubated with indicated primary antibodies (HA: Rabbit, 3724, Cell Signaling, 1:1000; HSP60: Chicken, NBP3-05536, Novus Biologicals, 1:1000) diluted in blocking buffer for 1.5 h at room temperature. Samples were then washed 3x in 1x PBS and incubated with secondary antibodies (1:500) conjugated to AlexFluor-488 or AlexaFluor-555 diluted in blocking buffer for 1.5 h. Samples were washed 3x in 1x PBS and stored in PBS at 4 °C until imaged.

Imaging of the samples was done with a Leica Stellaris 8 confocal microscope with FLIM under 40x/1.2 numerical aperature (oil immersion, HCPL, APO, CS2, Leica Microsystems) objective lens with 2.0x zoom.

### Image analysis

All image analysis was performed in Fiji/ImageJ. Acquisition settings were held constant across conditions within an experiment, and all thresholds were fixed across conditions rather than set per image.

#### Nuclei counting for respirometry normalisation

After each Seahorse assay, cells were stained with DAPI and 2 fields per well were imaged at 20× magnification. The DAPI channel was thresholded using auto-threshold with dark background and converted to a binary mask, and touching nuclei were separated by watershed. Nuclei were counted with Analyze Particles using a size and circularity filter, with objects touching the image edge included. Counts from all fields in a well were averaged to give cell number per well.

#### mt-Keima quantification

Cells were imaged live and unfixed, since mt-Keima signal is pH-dependent and is not preserved by fixation. Images were acquired on a Leica Stellaris confocal microscope with FLIM as z-stacks with a step of 5 µm and voxel dimensions of 56.7nm laterally and 517nm axially. Regions of interest were defined as fields of view with 15-20 cells, and the number of cells within each ROI was counted manually. Within each ROI, acidic mt-Keima objects were segmented by applying an auto-threshold to the 561 nm channel, held constant across all conditions within an experiment. Objects were quantified in three dimensions using the 3D Objects Counter plugin, and the summed 555 nm-positive object volume within each ROI was divided by the cell count for that ROI.

### Quantification and statistical analysis

All experiments were performed in 3 independent biological replicates. Data are presented as mean ± standard deviation with individual replicate values overlaid. Comparisons were made by one-way ANOVA in GraphPad Prism 10. Significance is shown as * p < 0.05, ** p < 0.01, *** p < 0.001, **** p < 0.0001; ns, not significant.

## Acknowledgements

We would like to thank Louise Uoselis (Monash University), Marvin Skulsuppaisarn, and Michael Lazarou (Monash University), who contributed ideas, reagents, cell lines, and initial data analysis for mass-spectrometry experiments. The authors gratefully acknowledge the WEHI Proteomics facility for their support and assistance with this work. This study used BPA-enabled (Bioplatforms Australia) / NCRIS-enabled (National Collaborative Research Infrastructure Strategy) infrastructure located at the Monash Proteomics and Metabolomics Platform.

This work has been supported by an NHMRC Investigator Grant (GNT1178122) to DK, a University of Melbourne Scholarship to CJK, and the Nanyang Assistant Professorship Start-Up Grant to TNN (Nanyang Technological University, Singapore).

## Contributions

CJK and TNN conceived the project and designed experiments. CJK, GK and TNN performed experiments. CJK performed experimental data analysis. SIW and JY analysed mass-spectrometric data, guided by LFG. TNN and DK supervised the work. DK and CJK wrote the manuscript. All authors contributed to editing the manuscript.

## Expanded View figure legends

**Figure EV1.**
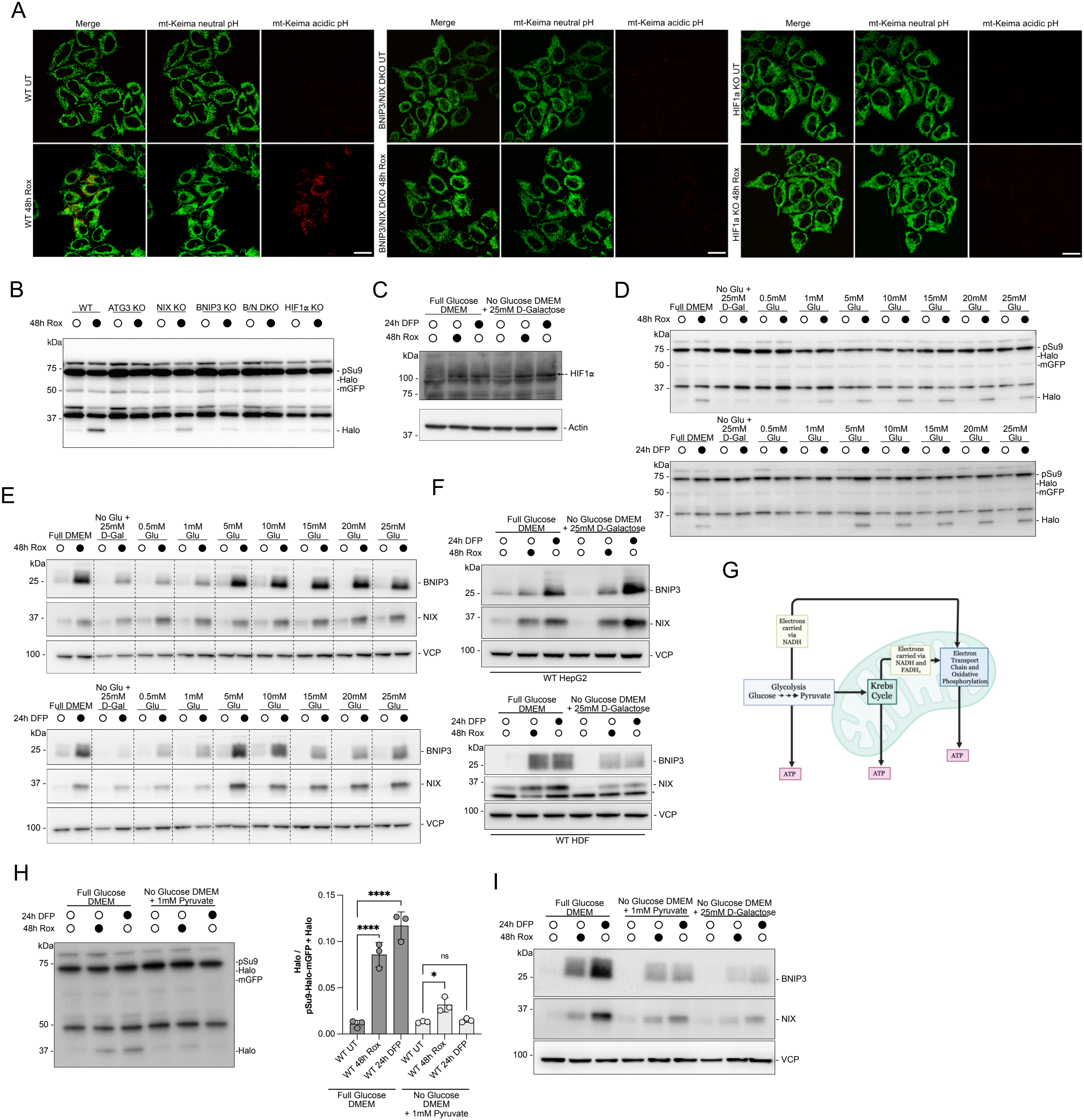
Glucose dependence of HIF1α-induced mitophagy — supporting data. **A** Representative confocal live-cell images of mt-Keima in WT, BNIP3/NIX DKO and HIF1α KO HeLa cells, untreated (UT) or treated with Roxadustat (80 µM, 48 h), shown as merge, neutral-pH (green) and acidic-pH (red) channels. Quantification is shown in Fig. 1A. Scale bar = 10 µm. **B** Representative immunoblot for the HaloTag processing assay quantified in Fig. 1B, across WT, ATG3 KO, NIX KO, BNIP3 KO, BNIP3/NIX DKO and HIF1α KO HeLa cells, left untreated (UT) or treated with Roxadustat (80 µM, 48 h). **C** Representative immunoblot of HIF1α and Actin in WT HeLa maintained in full-glucose DMEM or glucose-free DMEM with 25 mM D-galactose, left untreated (UT) or treated with Roxadustat (80 µM, 48 h) or DFP (1 mM, 24 h). **D** Representative immunoblots for the glucose titration quantified in Fig. 1E, treated with Roxadustat (80 µM, 48 h) (upper) or DFP (1 mM, 24 h) (lower). Glu, glucose. **E** Representative immunoblots of BNIP3, NIX and VCP across the glucose titration shown in (**D**), treated with Roxadustat (80 µM, 48 h) (upper) or DFP (1 mM, 24 h) (lower). Glu, glucose. **F** Representative immunoblots of BNIP3, NIX and VCP in WT HepG2 (upper) and primary HDF (lower) maintained in full-glucose DMEM or glucose-free DMEM with 25 mM D-galactose, left untreated (UT) or treated with Roxadustat (80 µM, 48 h) or DFP (1 mM, 24 h). Asterix marks non-specific band. **G** Schematic of cytosolic and mitochondrial ATP production. Glycolysis converts glucose to pyruvate in the cytosol, yielding ATP directly and transferring electrons to NAD⁺ to form NADH. Pyruvate enters mitochondria and is oxidised in the Krebs cycle, which yields further ATP and generates NADH and FADH₂. Electrons carried by NADH from glycolysis and by NADH and FADH₂ from the Krebs cycle are delivered to the electron transport chain, where oxidative phosphorylation produces the majority of cellular ATP. Pyruvate supplied exogenously enters the Krebs cycle directly and therefore supports oxidative ATP production without passing through glycolysis. **H** Mitophagy shown as pSu9-Halo-mGFP processing in WT HeLa maintained in full-glucose DMEM or in glucose-free DMEM supplemented with 1 mM pyruvate, left untreated (UT) or treated with Roxadustat (80 µM, 48 h) or DFP (1 mM, 24 h). Representative immunoblot (left) with quantification (right). **I** Representative immunoblots of BNIP3, NIX and VCP in WT HeLa maintained in full-glucose DMEM, glucose-free DMEM with 1 mM pyruvate, or glucose-free DMEM with 25 mM D-galactose, treated as in (**H**). *Data information:* Data are mean ± SD of n = 3 independent biological replicates per. Significance was assessed by One-Way ANOVA with Fisher’s LSD test, ns = not significant; *P < 0.05; ****P < 0.0001.

**Figure EV2.**
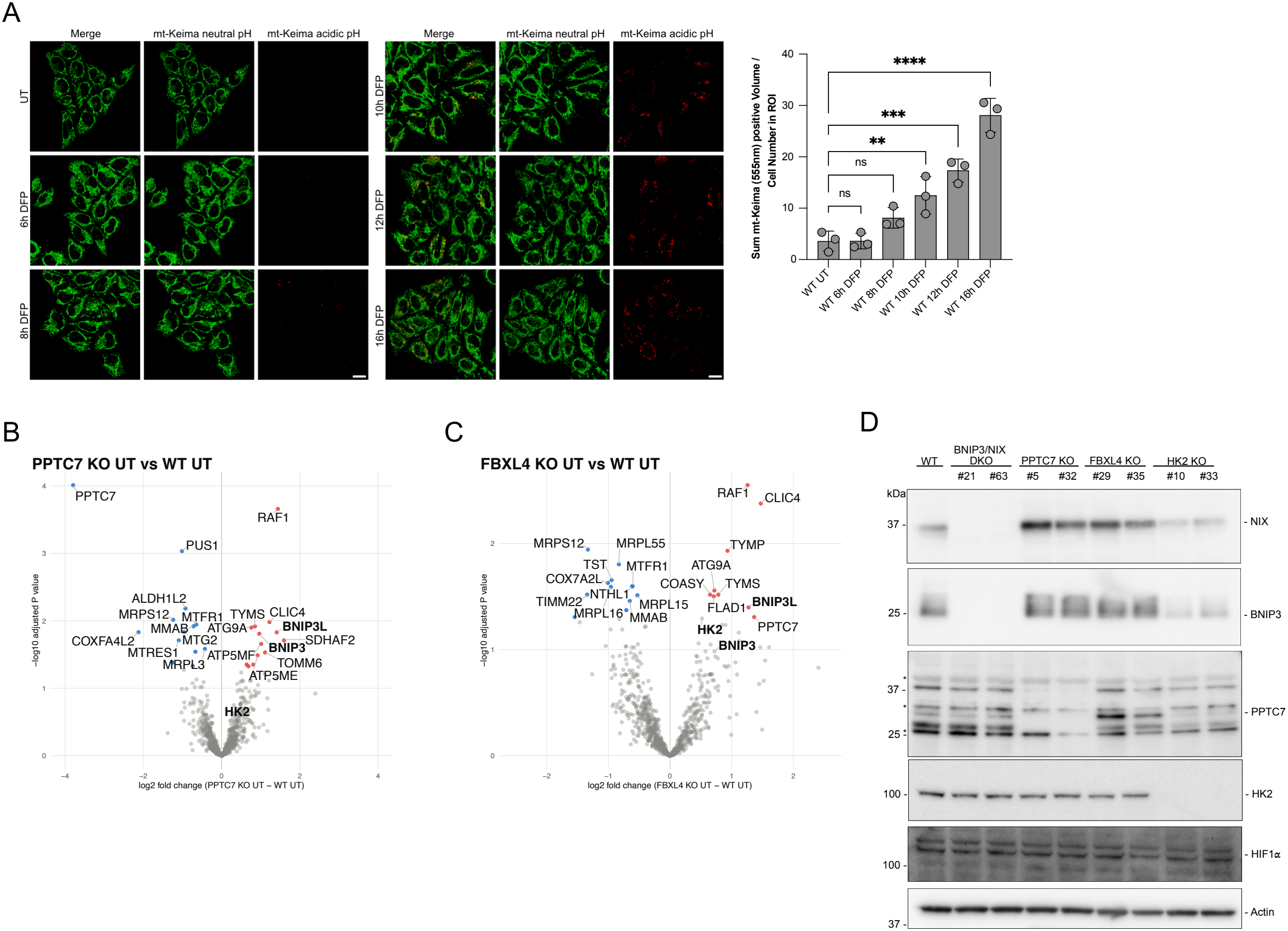
Mitochondrial outer membrane proteomics — supporting data. **A** Representative live-cell confocal images of mt-Keima with quantification shown as the sum of mt-Keima (λ=555 nm) positive volume per cell number in ROI, in WT HeLa cells treated with 1 mM DFP for the indicated times. Scale bar = 10 µm. **B** Volcano plot comparing the MOM surface proteome of untreated PPTC7 KO cells with untreated WT cells. Significantly enriched proteins are shown in red and significantly depleted proteins in blue. Grey dots indicate proteins that are not significantly enriched or depleted. Axes show log₂ fold change against −log₁₀ adjusted *P* value. **C** Volcano plot comparing the MOM surface proteome of untreated FBXL4 KO cells with UT WT cells. Significantly enriched proteins are shown in red and significantly depleted proteins in blue. Grey dots indicate proteins that are not significantly enriched or depleted. Axes show log₂ fold change against −log₁₀ adjusted *P* value. **D** Representative immunoblots of WT, BNIP3/NIX DKO (clones #21, #63), PPTC7 KO (clones #5, #32), FBXL4 KO (clones #29, #35) and HK2 KO (clones #10, #33) HeLa, probed for NIX, BNIP3, PPTC7, HK2, HIF1α and Actin, from n=3 biological replicates. Asterix marks non-specific band. *Data information:* Data are mean ± SD of n = 3 independent biological replicates. Significance was assessed by One-Way ANOVA with Fisher’s LSD test, ns = not significant; **P < 0.01; ***P < 0.001 ; ****P < 0.0001.

**Figure EV3.**
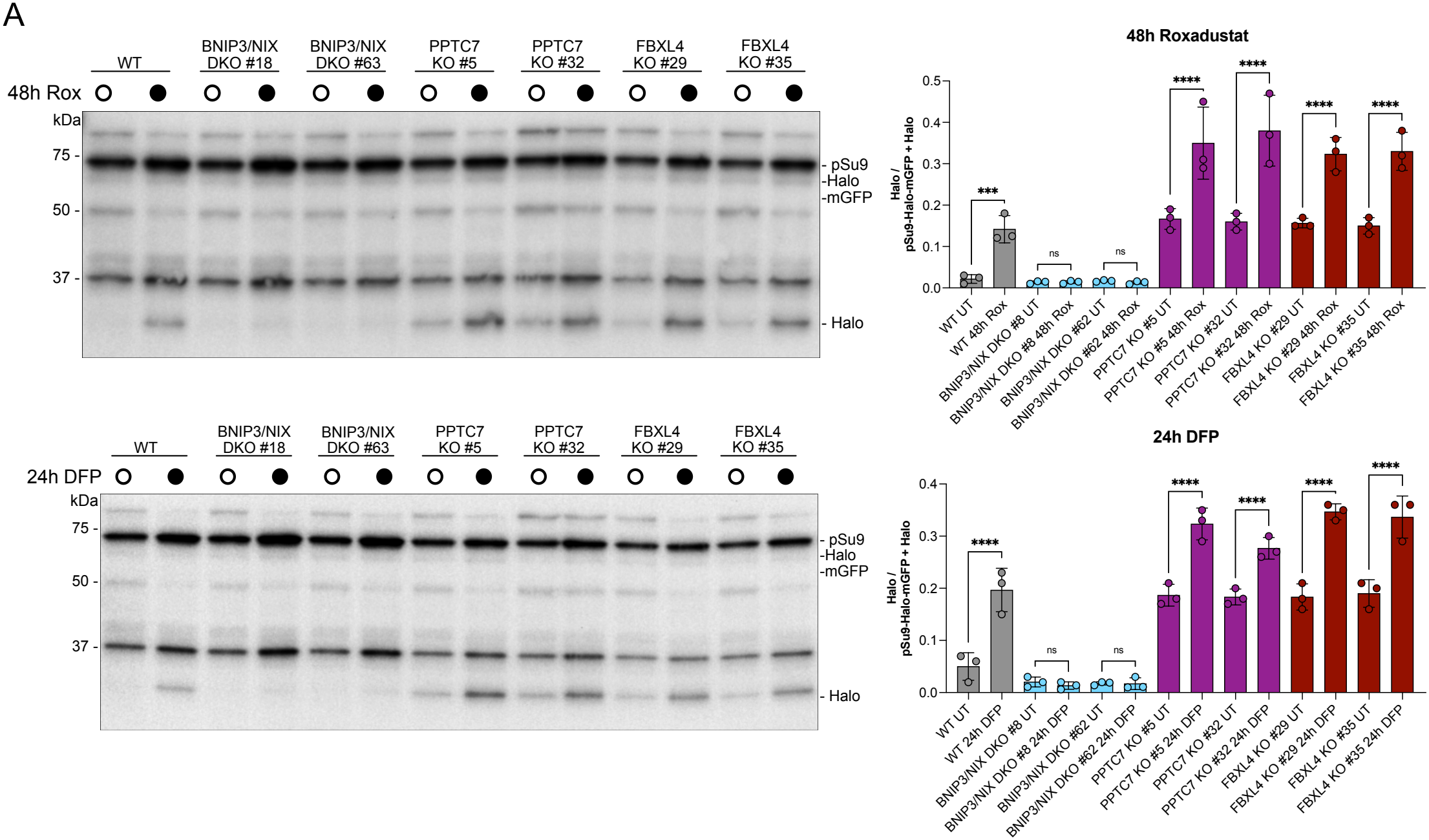
Mitophagy in receptor-turnover mutants — supporting data. **A** Mitophagy shown as pSu9-Halo-mGFP processing in WT, BNIP3/NIX DKO (clones #18, #63), PPTC7 KO (clones #5, #32) and FBXL4 KO (clones #29, #35) HeLa cells, untreated (UT) or treated with Roxadustat (80 μM, 48 h, upper) or DFP (1 mM, 24 h, lower). Representative immunoblots (left) with quantification (right). *Data information:* Data are mean ± SD of n = 3 independent biological replicates. Significance was assessed by One-Way ANOVA with Fisher’s LSD test, ns = not significant; ***P < 0.001; ****P < 0.0001.

**Figure EV4.**
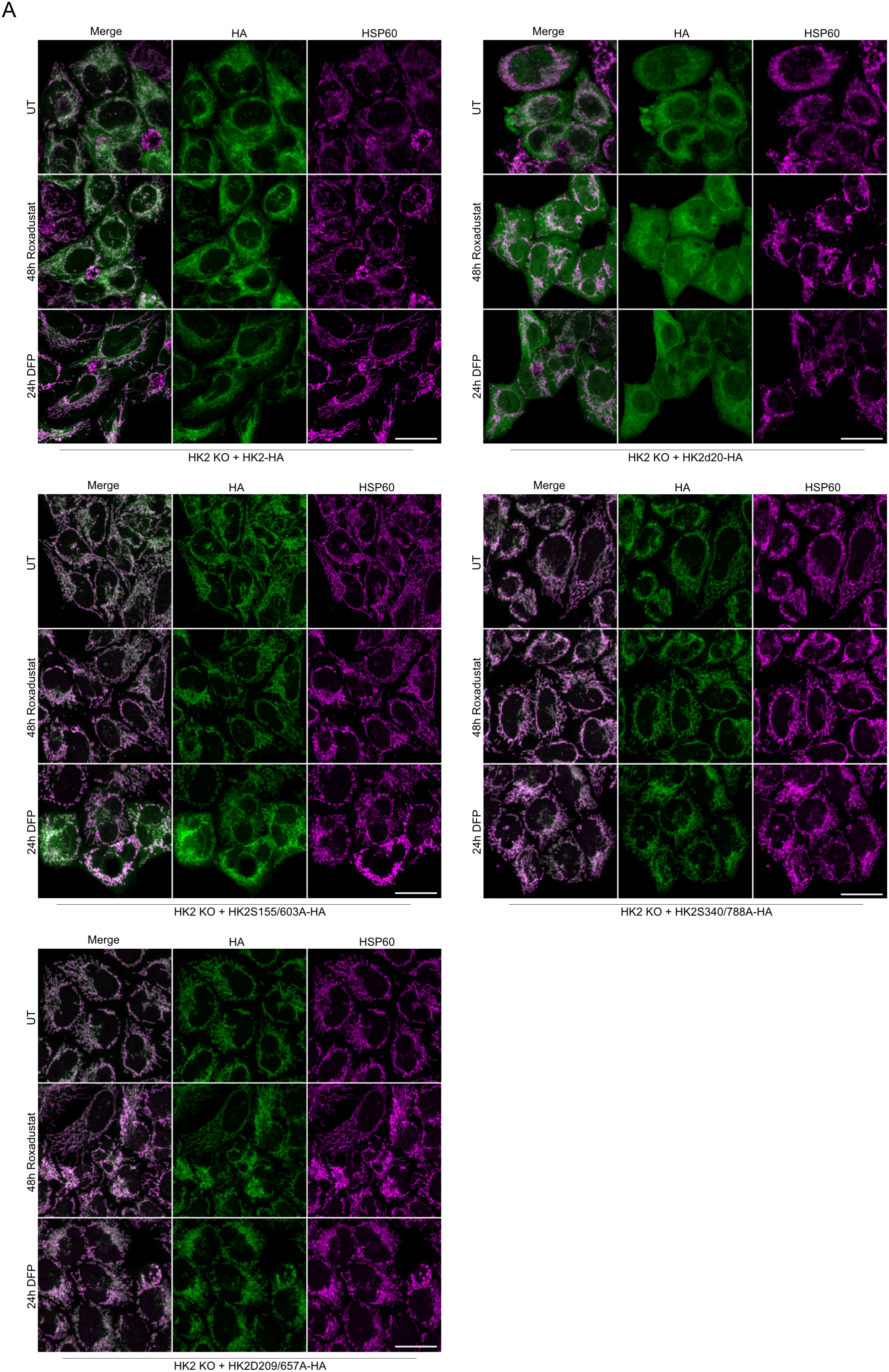
Localisation of HK2 variants — supporting data. **A** Representative confocal images of HK2 KO HeLa cells reconstituted with HK2-HA, HK2Δ20-HA, HK2 S155/603A-HA, HK2 S340/788A-HA, or HK2 D209/657A-HA, left untreated (UT) or treated with Roxadustat (80 μM, 48 h) or DFP (1 mM, 24 h), showing HA (green), HSP60 (magenta), and merged channels. Scale bar = 10 µm.

**Figure EV5.**
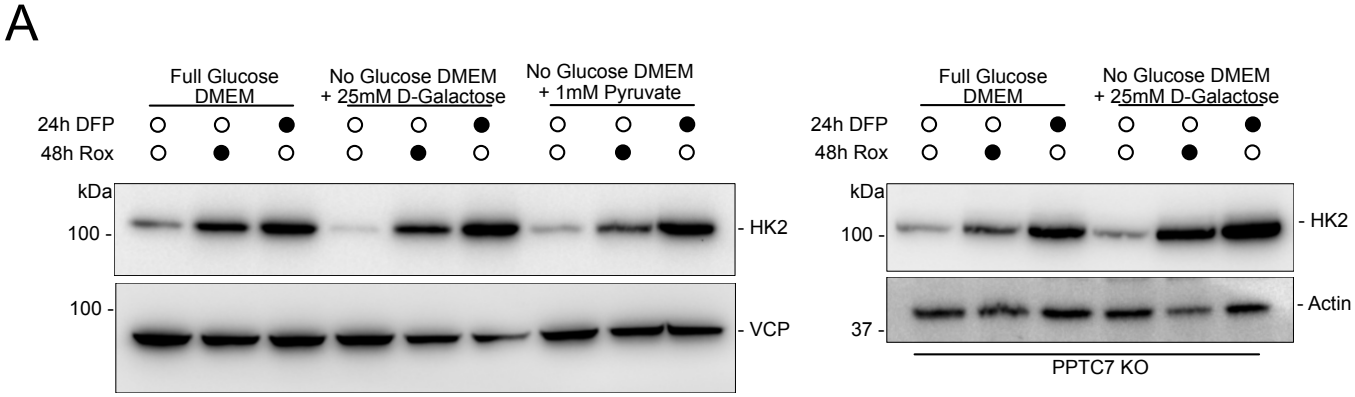
HK2 levels across carbon sources — supporting data. **A** Representative immunoblots of HK2, VCP and Actin in WT HeLa cells maintained in full-glucose DMEM, glucose-free DMEM with 25 mM D-galactose, or glucose-free DMEM with 1 mM pyruvate (left), and in PPTC7 KO HeLa cells maintained in full-glucose DMEM or glucose-free DMEM with 25 mM D-galactose (right), left untreated (UT) or treated with Roxadustat (80 μM, 48 h) or DFP (1 mM, 24 h).

**Figure EV6.**
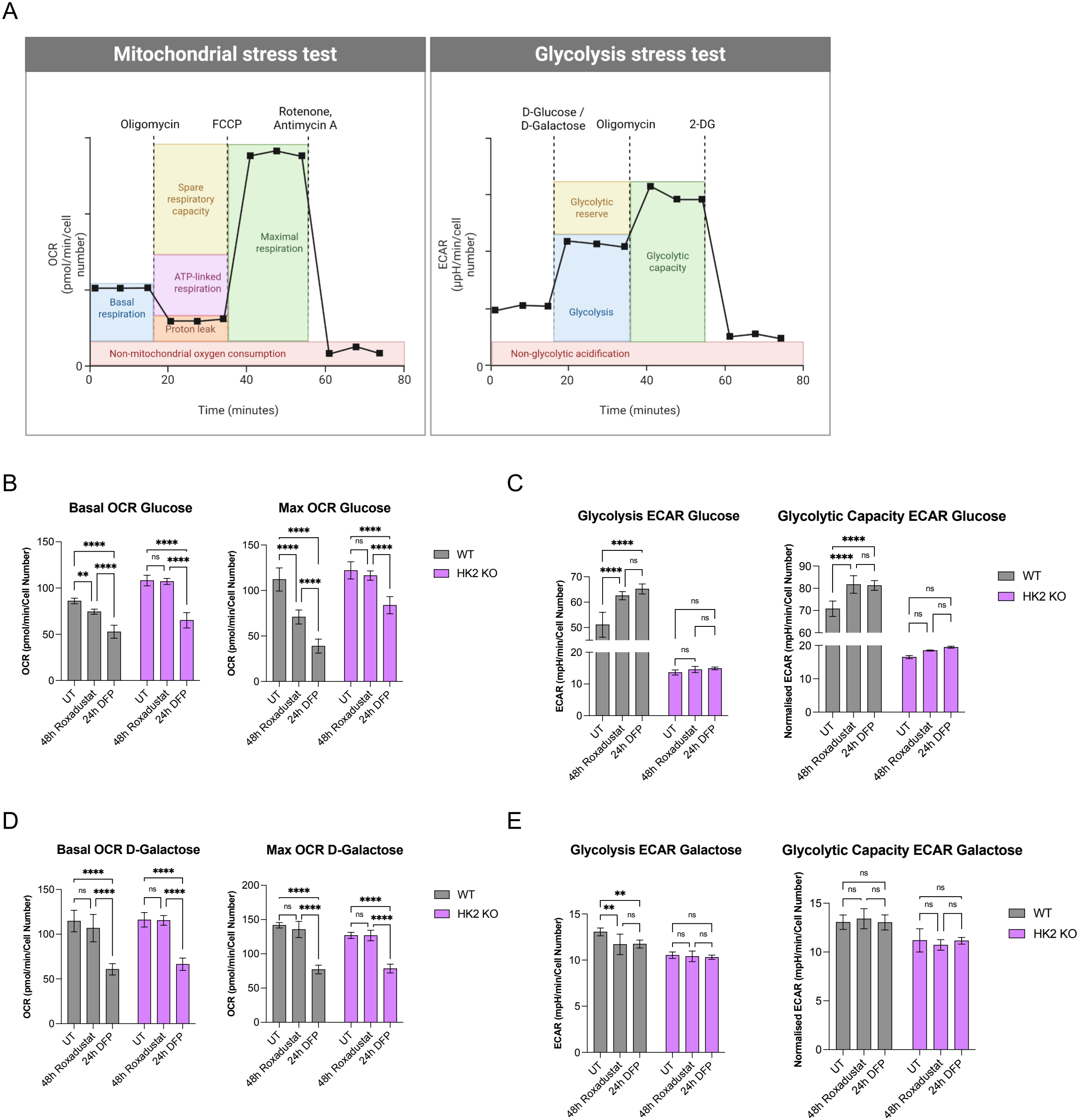
Seahorse trace quantification — supporting data. Representative Seahorse traces for all quantifications are shown in Fig 6. **A** (Left) Mitochondrial stress test. Oxygen consumption rate (OCR) was measured at baseline and after sequential injection of oligomycin (ATP synthase inhibitor), FCCP (OXPHOS uncoupler) and rotenone/antimycin A (complex I/III inhibitors). Basal respiration, ATP-linked respiration, proton leak, maximal respiration and spare respiratory capacity (maximal minus basal) are shown, corrected for non-mitochondrial oxygen consumption (OCR remaining after rotenone/antimycin A). (Right) Glycolysis stress test. Extracellular acidification rate (ECAR) was measured in glucose-free medium and after sequential injection of D-glucose (or D-galactose), oligomycin and 2-deoxy-D-glucose (2-DG). Glycolysis is the ECAR increase after sugar addition, glycolytic capacity is the maximal ECAR after oligomycin, and glycolytic reserve is capacity minus glycolysis. Non-glycolytic acidification is the ECAR before sugar addition and after 2-DG. OCR (pmol/min) and ECAR (mpH/min) are normalised to cell number. **B** Basal (left) and maximal (right) OCR in glucose medium. **C** Glycolysis (left) and glycolytic capacity (right) derived from ECAR in glucose medium. **D** Basal (left) and maximal (right) OCR in D-galactose medium. **E** Glycolysis (left) and glycolytic capacity (right) derived from ECAR in D-galactose medium. *Data information:* Data are mean ± SD of n = 3 independent biological replicates, with m = 5 technical replicates each. Significance was assessed by One-Way ANOVA with Fisher’s LSD test, ns = not significant; **P < 0.01; ****P < 0.0001.

